# A Fetal kidney reference separates tumor-specific from maturation-related expression and copy-number signals in favorable-histology Wilms tumor

**DOI:** 10.64898/2026.12.09.772588

**Authors:** Tobias K. Karakach, Jasmine Barra, Zara Forbrigger, Shivam Shah, Jack Brzezinski, Andrew J. Murphy

## Abstract

Wilms tumor (WT) is the most common childhood cancer of the kidney and arises from disrupted kidney development *in utero*. Its transcriptome is typically compared to that of a mature kidney, a practice that can make normal differences in maturation appear tumor specific. Whether a fetal kidney (FK) reference can better distinguish developmental signals from clinically relevant tumor alterations is yet to be comprehensively demonstrated. Here we show that using FK as the reference separates normal maturation from tumor-associated expression changes and improves inference of chromosomal alterations from tumor RNA. Across 153 favorable-histology WT samples, approximately 2,000 genes that a mature kidney comparison would attribute to tumor biology instead reflected normal maturation. Tumors retained proliferative and nephron progenitor programs but showed reduced expression of genes involved in stromal, vascular, and epithelial maturation. We developed a computational method, *Genome Crawler* along with a *R* package, which allowed us to infer chromosome 1q gain from tumor RNA in approximately 40% of primary tumors and 94% of metastatic tumors. RNA-derived 1q scores closely tracked DNA copy number measured by whole-genome sequencing (Spearman ρ = 0.90) and were associated with relapse after adjustment for stage in 271 independent cases. Expression of *MDM4* and *MCL1* increased with 1q copy number, nominating both as candidate therapeutic targets for functional testing. These findings support developmental referencing as a framework for interpreting tumor transcriptomes and justify prospective evaluation of RNA-derived 1q scores for relapse risk assessment. More generally, the developmental referencing framework paves the way for investigating molecular changes in other childhood disorders of the kidney that reactivate developmental programs such as congenital anomalies of the kidney and urinary tract.

**Significance:** Identifying which children with favorable histology Wilms Tumor are most likely to experience disease recurrence remains a clinical challenge. We show that comparing tumors with developing rather than mature kidney separates normal maturation from tumor-associated changes and improves detection of chromosomal alterations from tumor RNA. Gain of chromosome 1q, an established marker of poor prognosis, was inferred in about 40% of primary tumors and 94% of metastatic tumors. The RNA-derived 1q score closely tracked DNA copy number and was associated with relapse beyond what disease stage alone explained. Higher expression of *MDM4* and *MCL1* with 1q gain identifies two candidate drug targets for functional testing. These findings support prospective evaluation of tumor RNA for relapse risk assessment and establish a framework for studying other childhood cancers rooted in disrupted organ development.

**Translational Statement:** Identifying children with FHWT at increased risk of relapse remains clinically challenging. Using fetal kidney as a reference, we distinguished tumor-associated expression changes from normal maturation and inferred chromosome 1q gain from tumor RNA. The RNA-derived 1q score closely tracked DNA copy number and was associated with relapse after stage adjustment in 271 independent cases. Higher expression of *MDM4* and *MCL1* in tumors with 1q gain nominates both as candidate drug targets. These findings support prospective evaluation of RNA-based risk stratification and functional testing of whether 1q-gained tumors depend on either target.

## Introduction

Wilms Tumor (WT) or nephroblastoma, is the most common childhood cancer of the kidney and arises due to stalled or dysregulated nephrogenic programs^1,2^. WT classically has three histologic components. The blastema derives from nephron progenitor cells that fail to complete the mesenchymal-to-epithelial transition (MET), while the stromal and epithelial components reflect partial differentiation^2,3^. Clonal precursors of WT are detectable in morphologically normal kidney tissue, consistent with a tumor origin during nephrogenesis^4^. Single-cell sequencing studies show that WT cells resemble fetal kidney (FK) cell types^5,6^.

In North America, treatment follows protocols developed by the National Wilms Tumor Study (NWTS) and the Children’s Oncology Group (COG), which have improved long-term survival to more than 90%^7,8^. However, about 15% of patients with favorable histology Wilms Tumor (FHWT) relapse, and roughly half of those who relapse die of their disease^7,9^. Survivors can experience late effects including renal dysfunction^10^.

Molecular risk stratification for patients with FHWT includes chromosome 1q gain, which occurs in more than 25% of FHWTs and is associated with poorer outcomes in both COG and International Society of Paediatric Oncology (SIOP) cohorts^11,12^. Other prognostic markers include a combined loss of heterozygosity (LOH) at 1p and 16q^13^, as well as *WT1* mutations and 11p15 LOH in very-low-risk tumors^14^. Combined 1p/16q LOH is rare and many patients with FHWT experience disease relapse without any established markers^13,15^. The SIOP and COG protocols differ in the sequence of chemotherapy and surgery. SIOP generally begins with chemotherapy before partial or complete nephrectomy, while COG generally begins with surgery followed by chemotherapy. Patient outcomes have been broadly similar under the two approaches^7,16^.

The search for genomic markers that improve relapse risk prediction in FHWT continues. In bulk RNA studies, the choice of reference influences which genes are identified as differentially expressed and which shifts in cell composition and copy-number alterations are attributed to the tumor^17–20^. Although the mature kidney is the usual comparator, prior studies place WT near the earliest committed stages of nephron formation and show that tumors share imprinted and stemness genes with fetal renal progenitors^3,21,22^. Comparing WT with mature kidney can therefore make normal developmental differences appear tumor specific. Fetal comparisons in WT have relied on small, array-based datasets processed separately from the tumors, although developmentally matched references have clarified the biology of other embryonal tumors^23–25^.

Here, we reasoned that if WT is a disorder of nephrogenesis, a mature reference mixes the tumor’s own changes with the normal maturation of the kidney. We therefore uniformly reprocessed 153 FHWTs from the Therapeutically Applicable Research to Generate Effective Treatments (TARGET) initiative and the Molecular Profiling to Predict Response to Treatment (MP2PRT) program, 33 FK samples from two studies spanning 5–21 weeks post-conception, and 22 preoperatively treated SIOP tumors with matched non-neoplastic kidney^26,27^. We compared fetal and mature kidney references to distinguish tumor-specific expression from normal maturation. To assess treatment-associated differences, we used each cohort’s non-neoplastic kidney to calibrate COG–SIOP comparisons and accounted for normal kidney admixture. Finally, we developed *Genome Crawler* to infer copy-number alterations from tumor RNA using the FK reference. We validated RNA-derived 1q gain against whole-genome sequencing and tested its association with relapse in an independent cohort.

## Materials and Methods

### Data and Processing

Read counts of 153 FHWT (94 primary, 28 recurrent and 31 metastatic; 42 anaplastic tumors excluded) and 6 adjacent normal kidneys were taken from the TARGET-WT and MP2PRT-WT projects of the Genomic Data Commons (GDC)^28^, which use the GDC STAR mRNA-seq workflow. Fetal kidney (24 samples of E-MTAB-6814 at 5–20 weeks post conception (wpc) and 9 of GSE100859 at 9.5–21 wpc^26,27^ and 10 postnatal samples of E-MTAB-6814 were realigned from raw reads with the same workflow; 115 GTEx v10 kidney samples completed the normal kidney group (131 samples; *Supplementary Table S1*). Because each sample type came from its own sources, data source was corrected with a model that protected sample type and aligns every source to TARGET where postnatal E-MTAB-6814 samples (which share the normal kidney type with GTEx and TARGET) carried this correction to the fetal samples of the same study. Sixty-three genes on which the TARGET normal kidneys disagreed with other normal kidneys were removed (*Supplementary Methods*). Gene sets were defined on 16 291 genes in 317 samples. All data is public and de-identified.

### Differential Expression

We used limma–voom to compare each group with the 33 FK samples, defining differential expression as an adjusted *P* < 0.05 and an absolute log₂ fold change (LFC) > 1. For groups substantially larger than the fetal reference, we drew 33 samples with replacement in each of 100 iterations and repeated the differential expression analysis for every draw. We retained genes that met both thresholds in the same direction in at least 95 of the 100 analyses. To compare references at equal sample size, we drew six TARGET primary tumors with replacement in each of 1,000 iterations. In each iteration, we compared the same tumor draw separately with six TARGET adjacent normal kidneys and six FKs. We used clusterProfiler to test each gene set defined by these comparisons for enrichment of Gene Ontology biological processes. We estimated the proportions of six cellular compartments, including blastema, epithelium, and stroma, by deconvolution using curated marker signatures pruned against the study data. We included the estimated proportions as covariates in sensitivity analyses. We resolved developmental programs from 30 samples in the E-MTAB-6814 time-course using error-modeled multivariate curve (EMOGEA)^29^.

### Pre-operative Chemotherapy tumor data

GSE303967^30^ contains total-RNA libraries of 22 tumors and 23 non-neoplastic kidneys (NNK) from 27 patients treated with vincristine and actinomycin D before nephrectomy; 20 FHWT (13 viable, 7 regressive) were analyzed after realignment with the GDC workflow. COG and SIOP samples entered one limma-voom model with patient as a block, and the treatment-associated change of a gene was the difference between the tumor-versus-normal contrasts of the two cohorts. For each tumor, the fraction of admixed normal kidney was fitted on adult kidney genes, which neither FK nor tumors express, and every other gene class was compared with the value this fraction predicts. Gene classes were defined by the calls against FK: adult kidney genes, the shared fetal–tumor program, fetal-specific genes and tumor-specific genes (immune and other). Differences between cohorts were tested with Wilcoxon tests and again with deconvolved compartment fractions as covariates (*Supplementary Methods*).

### Genome crawler positional analysis and copy number

We developed *Genome Crawler*, a computational method that slides a 10-Mb window along each chromosome in 1-Mb steps to infer coordinated differential expression along the transcriptome. It fits a Savitzky-Golay local polynomial to gene LFC against position and tests the window’s genes with a rotation gene-set test, which preserves the correlation between neighboring genes. A window was called at FDR < 0.05 and a smoothed change of at least 0.25 log_2_ units. We estimated a per-sample arm score, as the mean expression of an arm’s genes against FK, centered on the sample’s transcriptome-wide median; a score beyond the FK mean ± 3 SD is called high or low. We validated arm scores against ASCAT copy number from whole-genome sequencing of 64 MP2PRT tumors and against methylation-array copy number of 88 TARGET tumors, and compared with inferCNV, CaSpER and CNVkit run on the same counts^17–19^. For each of the 642 expressed 1q genes, we estimated the effect of 1q gain with limma (152 tumors, adjusted for cohort) and Spearman correlations with 1q copy number in each cohort. A gene was dosage-sensitive when it was higher with gain (false discovery rate [FDR] < 0.05) and correlated at ρ ≥ 0.3 in both cohorts. Drug–gene interactions were taken from DGIdb 5^31^.

### Clinical Outcome Cohorts

We also calculated a “fetal-likeness score” as the mean expression of genes enriched in FK minus the mean expression of genes enriched in tumors. We assessed its association with overall survival in 82 TARGET primary tumors (33 deaths) using Cox proportional hazards regression. The scores and their directions were then fixed and independently evaluated for their ability to predict relapse in 271 FHWT cases (84 relapses) from two COG microarray series (GSE31403 and GSE10320)^22,32^. Predictive performance was assessed using the area under the receiver operating characteristic curve (AUC) and logistic regression adjusted for study series and disease stage, with gene expression standardized to z-scores within each series. Each score was benchmarked against 1,000 randomly generated signatures of matched size, as well as established 1q expression and proliferation scores. All analyses were performed in R 4.4.1 (Race for Your Life), with code available as described under Data Sharing.

## Results

### Wilms Tumors sit at, and beyond, the earliest stage of kidney development

After batch correction, fetal kidney (FK) occupied an intermediate transcriptional position between WT and normal kidney with average expression differences of 0.58–0.62 variance-stabilized units relative to the tumor groups and 0.74 relative to normal kidney. Principal component (PC) 1 explained 54.6% of the variance and tracked maturation from fetal development through adulthood. Within FK, PC1 increased with gestational age (Spearman ρ = 0.87, *P* = 3 × 10⁻¹¹; ρ = 0.90 in the independent fetal dataset). PC2 explained a further 6.9% of the variance and separated FK from most tumors. Along PC1, 86% of tumors scored below the earliest fetal sample, placing most tumors beyond the early end of the sampled developmental trajectory (**Figure 1 a, b**). Error Model Gene Expression Analysis (EMOGEA) resolved four transcriptional programs in the kidney time course. The first two peaked during fetal development, at 5 weeks post-conception (wpc) for the *TEX10* program and 15 wpc for the *COL1A1* program. The remaining two, represented by *C5AR2* and *UMOD*, were most active postnatally (**Figure 1 c**). Primary, recurrent, and metastatic tumors showed similar expression across the four representative genes, with high *TEX10* and low *C5AR2* and *UMOD*. Mean *UMOD* expression in these groups was 0.06–0.08 log₂ (CPM + 1), close to kidney at 5–8 wpc (0.04) and well below adjacent normal kidney (13.3). The SIOP epithelial subgroup showed higher *UMOD* expression that overlapped the postnatal kidney range. As a methodological validation, independent fetal data, which were excluded from the EMOGEA decomposition, closely matched late embryonic samples across all four genes (**Figure 1 d**). The early *TEX10* program was enriched for DNA metabolism, chromosome organization, cell division, and ureteric bud development, while the fetal *COL1A1* program was enriched for extracellular matrix organization, angiogenesis, and Notch signaling. The postnatal programs were associated with ion transport and renal absorption and were depleted for gene sets related to metanephros development and Wnt signaling (**Figure 1 e-g**). FHWT thus retains features of early nephrogenesis, even as most tumors extend beyond the early end of the sampled maturation axis. The transcriptional data, however, leave the timing of this divergence unresolved.

**Fig. 1.**
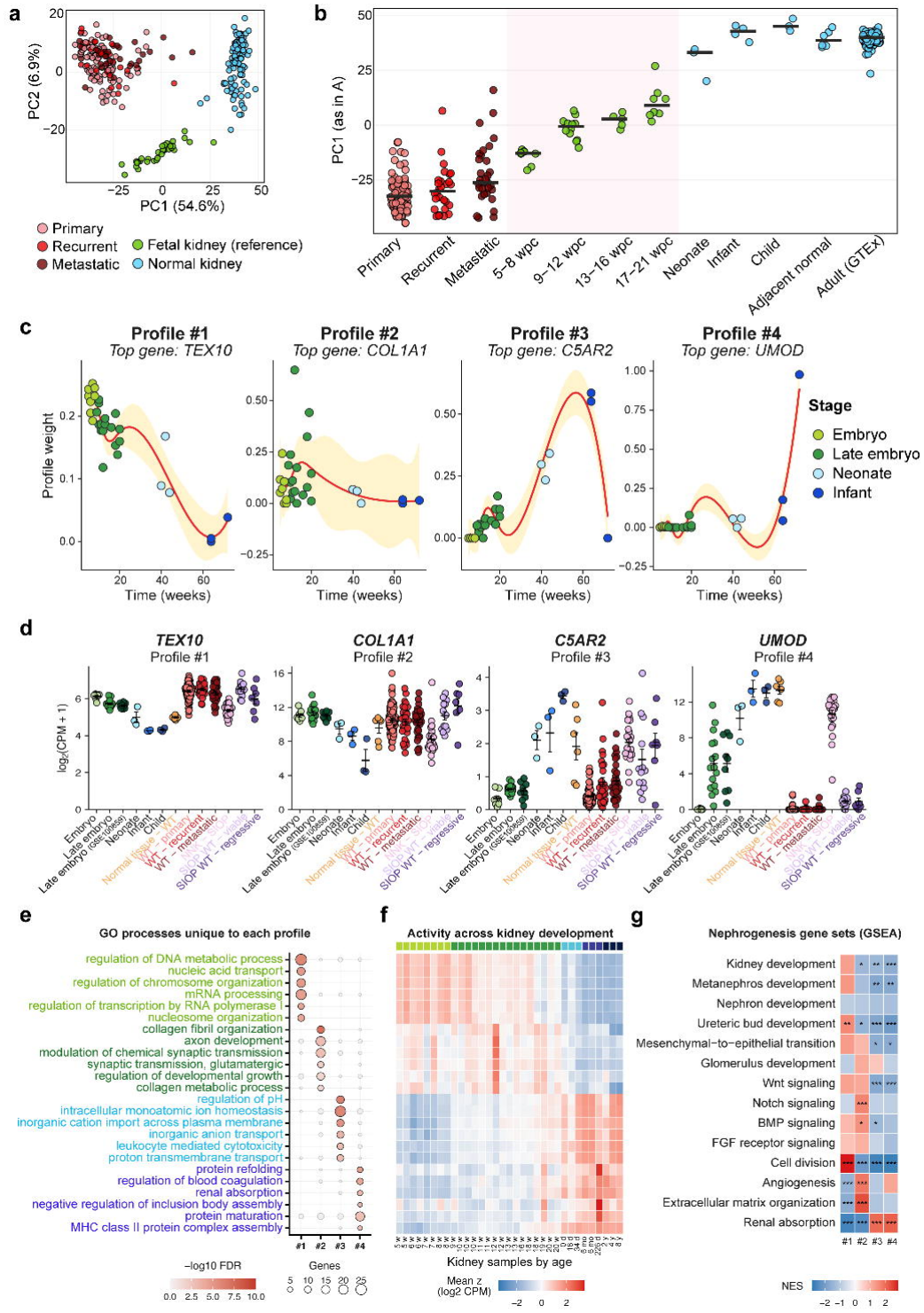
Developmental transcriptional programs reveal the early embryonic-like state of FHWT. **(a)** Principal component analysis (PCA) of the 2,000 most variable genes across 360 samples. Each point represents one sample, colored by group: primary, recurrent, or metastatic FHWT, fetal kidney (reference), or normal kidney. **(b)** PC1 scores from panel (**a)** shown by tumor group and kidney reference group. Fetal samples are grouped by weeks post-conception (wpc), followed by neonatal, infant, child, tumor-adjacent normal, and adult (Genotype-Tissue Expression, GTEx) kidney samples. **(c)** EMOGEA decomposition of kidney developmental transcriptomes identifies 4 temporal expression profiles corresponding to early embryonic (profile 1), mid-gestational (profile 2), and postnatal (profiles 3 and 4) programs. Points show individual sample weights, red curves show smoothed temporal trends, and shaded bands indicate uncertainty. The highest-ranking genes are *TEX10*, *COL1A1*, *C5AR2*, and *UMOD* for profiles 1–4, respectively. **(d)** Expression of the highest-ranking gene from each profile across developmental kidney reference samples, tumor-adjacent normal kidney (normal tissue – WT), primary, recurrent, and metastatic FHWT, and the SIOP cohort groups shown (non-neoplastic kidneys, NNK). Expression is plotted as log₂ (CPM + 1). Independent fetal data, excluded from the EMOGEA decomposition and used for validation, are from GSE100859 **(e)** Gene Ontology (GO) enrichment of the top 200 genes assigned to each profile highlights DNA metabolism and chromosome organization (profile 1), collagen organization and developmental growth (profile 2), ion homeostasis and transport (profile 3), and renal absorption and protein maturation (profile 4). Circle size indicates the number of genes associated with each process, color intensity represents −log₁₀(FDR), and outlined circles denote FDR < 0.05. **(f)** Heatmap of profile-associated GO processes across kidney samples ordered by age. Colors represent mean standardized log₂(CPM) expression (z-scores) for genes associated with each process, showing the transition from embryonic programs to postnatal functional maturation. **(g)** Gene set enrichment analysis (GSEA) of nephrogenesis-related pathways across the four profiles. Red and blue indicate positive and negative normalized enrichment scores (NES), respectively. Asterisks indicate statistical significance (*FDR < 0.05, **FDR < 0.01, ***FDR < 0.001).

### Against fetal kidney (FK), tumors share a proliferative program but lack organized tissue

Relative to FK, primary, recurrent, and metastatic tumors differed in the expression of 2,010, 2,792, and 2,606 genes respectively, compared with 3,236 genes distinguishing fetal from normal kidney (**Figure 2a**). Tumors retained proliferative and progenitor-associated programs characteristic of FK with proliferation and progenitor genes, including *MKI67*, *TOP2A*, *BUB1*, *NCAM1* and *MEX3A*, expressed as highly in tumors as in FK but were 23- to 43-fold lower in normal kidney (**Figure 2b**) ^21^. Other genes, including SIX2 and CRABP2, were expressed at even higher levels in tumors than in FK. Notably, SIX2, a key transcription factor maintaining nephron progenitor identity, was approximately 100-fold higher across all tumor groups, consistent with an expansion or persistence of early nephron progenitor-like states. PRAME, a tumor antigen that represses retinoic acid receptor signaling^33^, was about 190- to 340-fold higher than in FK in every tumor group and was as low in normal kidney as in FK; it was among the Wilms tumor signature genes of an earlier array comparison with FK^3^ and is now a target of T-cell therapy in advanced nephroblastoma^34^. The principal differences between FK and tumors reflected a loss of coordinated tissue maturation alongside the acquisition of tumor-associated programs. We call the genes that differed from FK in the same direction in all three tumor groups the ***fetal-reference signature***: 985 genes higher in FK than in primary, recurrent and metastatic tumors alike, and 679 higher in all three tumor groups (*Supplementary Data S1*). The fetal-higher genes were enriched for extracellular matrix, vasculature and epithelial differentiation, a deficit of organized stroma, vasculature and maturing epithelium in tumors, and the tumor-higher genes for antigen presentation, with a neural-like program further down (**Figure 2c**).

**Figure 2.**
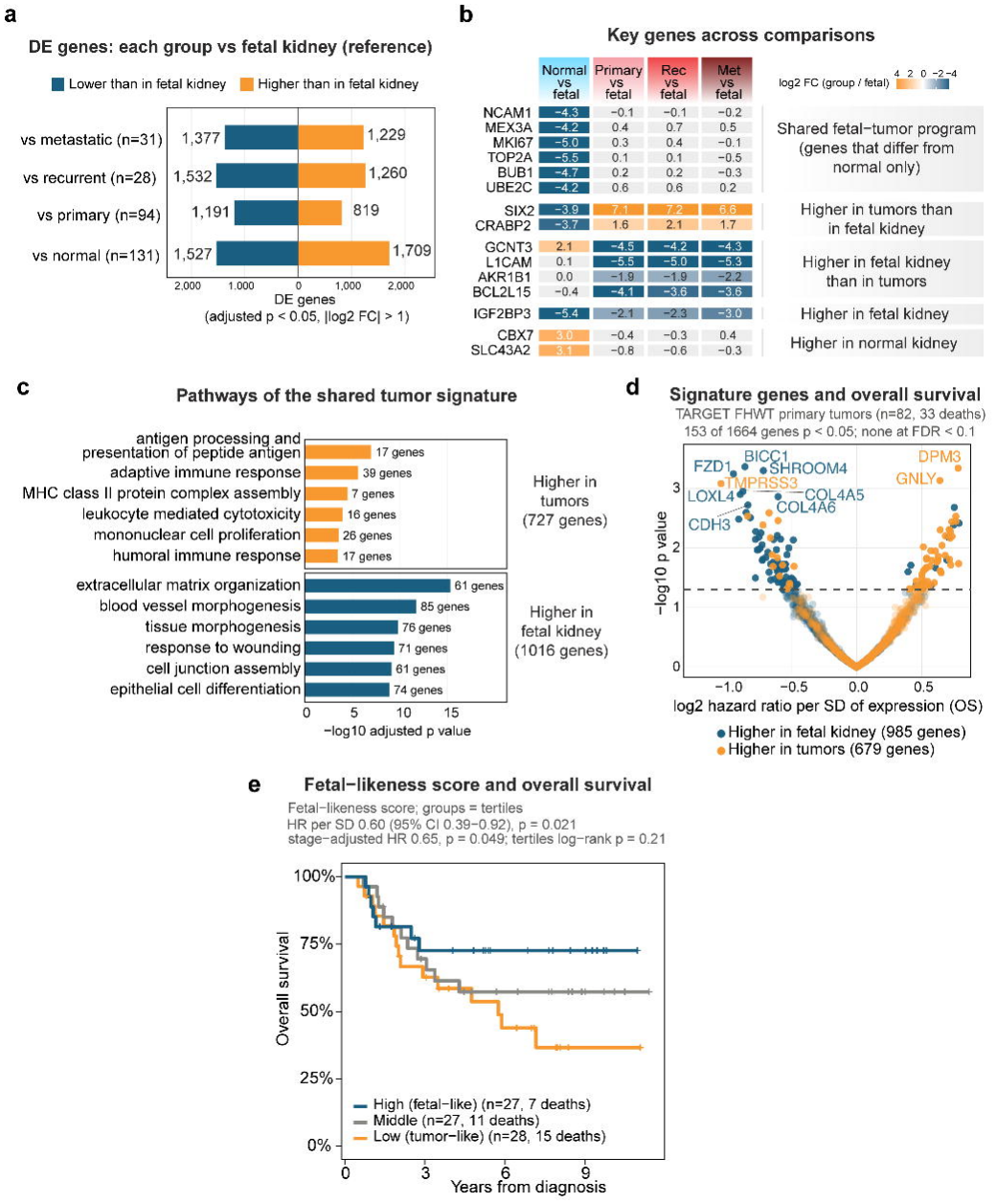
FK and FHWT share proliferative programs but differ in developmental maturation and clinical outcome. **(a)** Differentially expressed genes (DEGs) between fetal kidney (n = 33) and primary (n = 94), recurrent (n = 28), and metastatic (n = 31) FHWT, and normal kidney (n = 114), after batch correction. **(b)** Representative genes distinguishing shared fetal–tumor proliferative programs (NCAM1, MEX3A, MKI67, TOP2A, BUB1, UBE2C), tumor-enriched progenitor programs (SIX2, CRABP2), and fetal-enriched differentiation programs (GCNT3, L1CAM, AKR1B1, BCL2L15). Genes differing only between fetal and normal kidney illustrate developmental maturation changes excluded from tumor-specific comparisons. **(c)** Gene Ontology enrichment of genes consistently higher in all three tumor groups (727 genes) or FK (1,016 genes). Tumor-enriched genes predominantly involve immune responses and antigen presentation, whereas fetal-enriched genes reflect extracellular matrix organization, vascular morphogenesis, and epithelial differentiation. **(d)** Kaplan–Meier overall survival curves stratified by tertiles of fetal-likeness scores, illustrating improved survival among tumors retaining FK transcriptional features (HR per SD = 0.59, 95% CI 0.38–0.92; *P* = 0.019). **(e)** Association of fetal–tumor signature genes with overall survival in TARGET primary FHWT (n = 82; 33 deaths). A fetal-likeness score was calculated for each tumor (*SI Appendix*, Methods) where higher scores indicate greater relative retention of FK transcriptional programs. The volcano plot shows gene-level log₂ hazard ratios per standard deviation (SD) of expression against statistical significance, with fetal-enriched (blue) and tumor-enriched (orange) genes distinguished.

These findings suggest that although tumors retain early proliferative and progenitor features, they lack the coordinated stromal, vascular, and epithelial differentiation characteristic of developing kidney. Importantly, a further 1,997 genes differed between fetal and normal kidney but not between FK and tumors. These maturation-associated genes would therefore be incorrectly interpreted as tumor-associated changes if mature kidney were used as the reference. These differences could not be explained solely by variation in tissue composition. After adjustment for deconvolved cellular compartments, 61–68% of fetal-enriched and 73–82% of tumor-enriched genes remained differentially expressed. Even stroma-rich tumors, which contained a greater stromal fraction than FK, lacked 86% of the fetal-enriched genes. Furthermore, analysis of the independent FK dataset, without batch correction, reproduced the direction of 87–89% of these expression differences (*Supplementary Figures S1 and S2*). On this basis we posit that FHWT retains early nephrogenic programs while failing to acquire the coordinated tissue organization and differentiation characteristic of normal kidney development, a distinction that remains robust across tumor compositions and independent fetal reference datasets.

We developed a “fetal-likeness” score by subtracting the mean expression of tumor-enriched genes from that of FK-enriched genes (*Supplementary Extended Methods*). In 82 relapse-selected TARGET patients, higher scores were associated with better overall survival (OS) across all four gene expression signatures (**Figure 2d**) derived from comparisons of WT with FK (HR 0.53–0.64 per SD). Three associations remained significant after stage adjustment. Mortality was 54–57% in the most tumor-like tertile and 15–26% in the most fetal-like tertile (**Figure 2 d, e**). However, in 271 independent FHWTs, whole-signature scores poorly discriminated relapse (AUC 0.54–0.57) whereas a prespecified 10-gene score showed modest discrimination (AUC 0.59). Whether fetal-likeness is associated with overall survival in independent cohorts remains unresolved.

### Adjacent normal kidney as a reference makes developmental differences appear tumor-specific

Wilms tumor (WT) sequencing studies typically use adjacent or other normal kidney as the reference. This comparison can make developmental differences appear tumor-specific and obscure expression changes detectable with a FK reference. At matched sample sizes, primary tumors yielded 2,851 consensus differentially expressed genes (DEGs) relative to six adjacent normal kidneys, and 591 relative to FK, consistent with greater transcriptional similarity to FK (**Figure 3 a**, *Supplementary Data S2*). The 1,170 genes upregulated only in the comparison with adjacent normal kidney were enriched for chromosome segregation and included *MKI67*, *TOP2A*, *NCAM1*, *MEX3A*, *OSR1*, and *ROBO2*, reflecting proliferative and progenitor programs shared with developing kidney. The 1,307 genes downregulated only in that comparison included genes involved in mature renal functions such as transport and monocarboxylic acid metabolism (*SCNN1A*, *CLCNKB*, *ATP6V0A4*, and *AQP6*; Supplementary Table S2). Most of these remained unchanged relative to FK at full sample size, consistent with a shared developmental state (**Figure 3 b**), while **Figure 3 c** shows how representative nephrogenic genes are expressed under this comparison.

**Figure 3.**
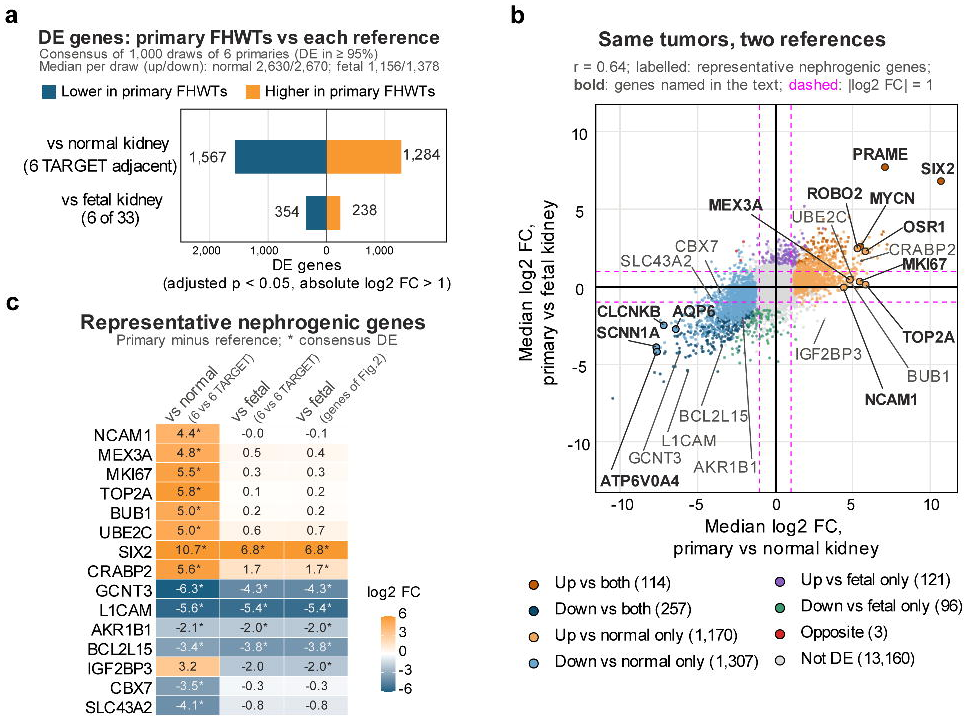
Using adjacent normal kidney as a reference makes developmental expression differences appear tumor-specific. In each of 1,000 draws, six TARGET FHWT were compared with six TARGET adjacent normal kidneys and six FKs sampled from 33. **(a)** Genes met consensus criteria if they had adjusted *P* < 0.05 and absolute log2 fold change (LFC) >1 in ≥95% of draws. The adjacent normal kidney comparison yielded 2,851 consensus genes (1,284 higher and 1,567 lower), versus 591 with FK (238 higher and 353 lower). The subtitle reports median counts per draw. **(b)** Median LFC relative to adjacent normal (x-axis) and FK (y-axis), colored by consensus category. Dashed lines mark LFC ±1. **(c)** Representative nephrogenic genes from Figure 2b in the matched-size comparisons and the full fetal comparison. * indicate consensus differential expression.

Only 371 genes were consistently differentially expressed against both references. These included elevated *SIX2*, *MYCN*, and *PRAME* and reduced expression of loop-of-Henle and collecting-duct genes. Most DEGs identified with the fetal reference changed in the same direction relative to adjacent normal kidney, although many lost statistical significance. HLA and antigen-processing genes were a notable example, with expression higher in tumors than in FK and lower than in adjacent normal kidney. Their apparent enrichment in the fetal comparison reflects the low baseline expression of antigen-presentation genes in developing kidney.

### Normal kidney separates pre-operative chemotherapy from cohort, protocol and admixture

In understanding the transcriptional difference between SIOP and COG cohorts, treatment status confounds with cohort and sequencing library protocol. In PCA, the first PC (51% variance), separates cohorts rather than tumors from normal kidney (*Supplementary Figure S3*). Of the 8,041 genes differentially expressed between SIOP and COG tumors, 5,226 showed the same direction of change between their respective normal kidney samples, consistent with differences between total-RNA and poly(A) library preparation (*Supplementary Figure S3*).

Differential expression analysis referencing tumors to their cohort-matched normal kidneys reduced this technical confounding. Treated tumors retained the direction of the fetal-reference signatures (r = 0.81 for fetal-enriched and 0.53 for tumor-enriched genes), but their expression differences from normal kidney were approximately halved (slope = 0.48; **Figure 4 a**). The fetal reference further helped distinguish changes in tissue composition from those associated with treatment using our admixture model. Treated tumors contained a greater proportion of admixed normal kidney tissue, with median fractions of 0.13 in viable and 0.25 in regressive tumors (**Figure 4 b**). After accounting for admixture and cellular composition, expression of the shared fetal–tumor program (−0.26 log₂ units, P = 9 × 10⁻⁵) and non-immune tumor-specific genes (−1.12, P = 9 × 10⁻³⁶) remained reduced. The median blastemal fraction also declined from 0.66 to 0.08–0.16, consistent with cytotoxic depletion of tumor cells. In contrast, the apparent increase in fetal-specific genes was no longer significant after adjustment for composition (+0.28, P = 0.07), indicating that it reflected stromal enrichment rather than renewed differentiation. Genome-wide, 2,442 genes were upregulated and 1,239 downregulated in treated tumors. Downregulated genes were enriched for chromosome segregation and DNA replication, whereas upregulated genes were associated with adaptive immune and inflammatory responses (**Figure 4 c**). Within the SIOP cohort, where library protocol and cohort effects were held constant, regressive tumors differed from viable tumors in only 189 genes, predominantly associated with antigen presentation, macrophage activity, and lysosomal function (CIITA, CD74, PSAP, CTSD). Thus, immune-related changes and normal tissue admixture were the principal features associated with increasing regression, whereas the remaining transcriptional differences could not be fully disentangled from cohort effects.

**Figure 4.**
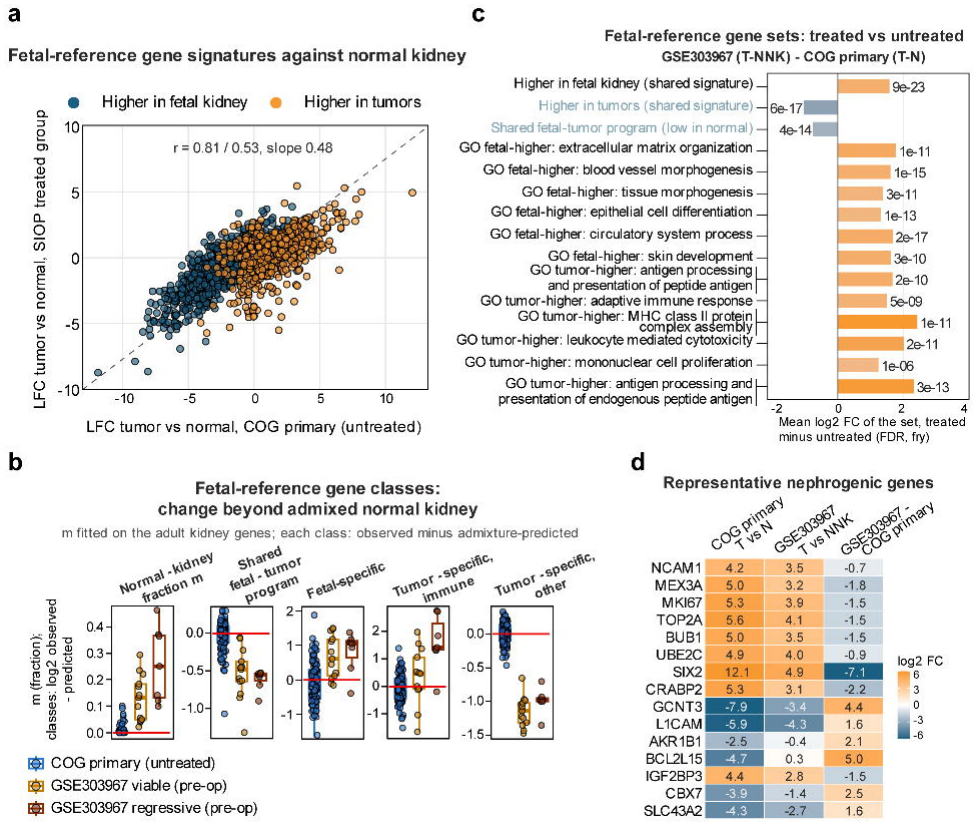
Fetal-reference gene expression and normal-kidney admixture in WT after preoperative chemotherapy. **(a)** Tumor-versus-normal log2 fold change (LFC) relative to cohort-matched normal kidney in treated SIOP tumors (GSE303967, y-axis) and untreated Children’s Oncology Group (COG) primary tumors (x-axis). Each point represents a fetal-reference signature gene. Cross-cohort correlations were *r* = 0.81 for fetal-enriched genes (blue) and *r* = 0.53 for tumor-enriched genes (orange). The slope across all expressed genes was 0.48, indicating approximately halved expression differences. The dashed line marks equality. **(b)** Boxplots show the normal-kidney fraction (*m*), estimated from adult kidney genes and observed, minus admixture-predicted log₂ expression by gene class. Median *m* was 0.13 in viable and 0.25 in regressive SIOP tumors. **(c)** Mean differences in tumor-versus-normal LFC (SIOP minus COG) for fetal-reference gene sets and selected GO categories. Differences were positive for the fetal-enriched set and displayed developmental and immune categories, and negative for the tumor-enriched set and shared fetal–tumor program. Bar labels show false discovery rates from the fry rotation gene-set test. **(d)** Heatmap of tumor-versus-normal (T vs N) LFC for representative nephrogenic genes (*also shown in Figure 2b*) in untreated COG and treated SIOP tumors (SIOP normal samples are referred to as non-neoplastic kidney, NNK), with SIOP (GSE303967) minus COG primary samples in the third column.

### Copy-number changes are read from tumor RNA and confirmed in DNA

We demonstrate that a FK referencing improves the distinction between genuine genomic alterations and transcriptional differences arising from normal kidney maturation. Using our *Genome Crawler* computational framework with a FK reference reveals several things. First, the dominant positional signal is a coordinated increase in gene expression across the entire long arm of chr 1 (1q), with shifts of +0.35, +0.68, and +0.67 log₂ units in primary, recurrent, and metastatic tumors, respectively, but no corresponding shift in normal kidney (**Figure 5 a and b**). This signal is driven by an increasing proportion of tumors with progression: 1q expression scores exceeded the FK range in 41% of primary, 71% of recurrent, and 94% of metastatic tumors (**Figure 5 c and d**). The scores are largely independent of tissue composition (|ρ| ≤ 0.27), supporting an underlying genomic alteration. Second, there are additional positional signals suggesting 16q loss in 32–39% of tumors and 7p loss in 13%, with the latter co-occurring with 7q gain more frequently than expected (35% versus 12%, P = 0.015) and, consistent with a possible isochromosome 7q event (*Supplementary Figure S4*). In contrast, elevated 6p expression is driven by the HLA gene cluster, reflecting coordinated immune-related expression rather than copy-number gain.

**Figure 5.**
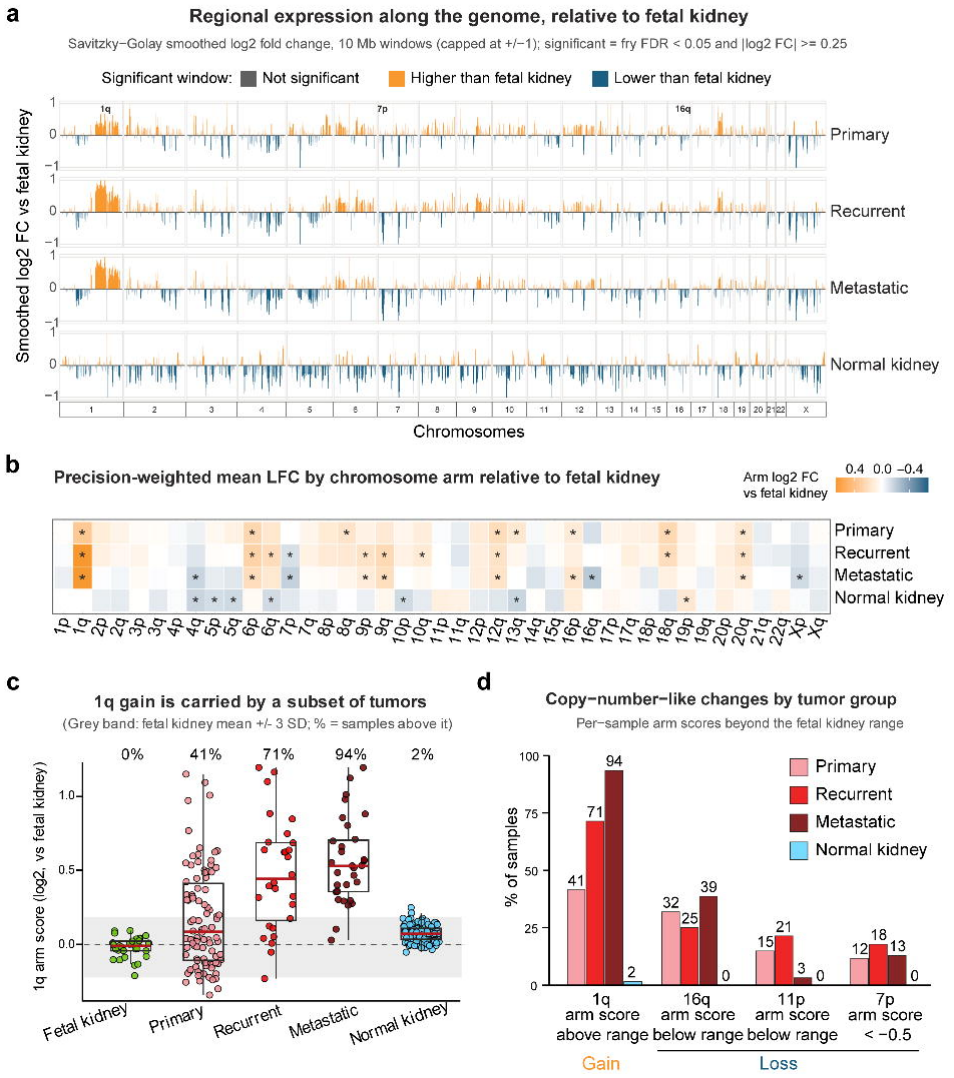
Fetal kidney-referenced *Genome Crawler* analysis identifies copy-number-like expression patterns in WT. **(a)** Savitzky–Golay-smoothed log2 fold change (LFC) relative to fetal kidney (FK) in 10-Mb genomic windows for primary, recurrent, and metastatic tumors and normal kidney. Values are capped at ±1. Orange and blue indicate higher and lower expression, respectively. Saturated colors mark windows meeting both the fry rotation gene-set test FDR threshold of <0.05 and an absolute LFC of ≥0.25. The strongest regional increase spans chromosome arm 1q. We also indicate a region of 7p and 16q loss. **(b)** Precision-weighted mean LFC by chromosome arm relative to FK. Asterisks indicate FDR<0.05 and absolute LFC≥0.125. Mean 1q expression increased by +0.35, +0.68, and +0.67 log₂ units in primary, recurrent, and metastatic tumors, respectively, with no comparable shift in normal kidney. **(c)** Per-sample 1q arm expression scores. The gray band spans the FK mean ± 3 standard deviations. Scores exceeded the upper limit in 41% of primary, 71% of recurrent, and 94% of metastatic tumors, and in 2% of normal kidney samples. **(d)** Percentages of samples with 1q scores above the FK range, 16q or 11p scores below that range, or 7p scores below −0.5. Low 16q and 7p scores were consistent with copy-number loss. Copy-neutral LOH at 11p produced little expression change and was poorly captured by the arm score.

Third, expression shifts on 4p, 7q, Xp, and 1p affected nearly all tumors rather than distinct subsets, suggesting tissue-level transcriptional differences rather than recurrent copy-number alterations. The absence of corresponding 1q, 16q, and 7p shifts in normal kidney further distinguished these tumor-associated signals from developmental expression patterns. Comparison with whole-genome sequencing confirmed that RNA-derived arm scores closely tracked DNA copy number, with correlations of 0.90 for 1q, 0.81 for 1p, 0.79 for 7p, and 0.71 for 16q (median 0.71 across 41 chr arms). This agreement was comparable to that between two independent DNA copy-number callers (0.66). The expression scores also distinguished tumors with and without the corresponding alterations, achieving an AUC of 0.97 for 1q gain (*Supplementary Figure S5*). Sequencing confirmed 7p loss in 8 of 64 tumors (12.5%), closely matching the 13% estimated from expression. Although deviations beyond the FK range provided sensitive indicators of copy-number change, they overestimated some partial or subclonal 1q gains and losses on chr arms affected by tissue-level expression shifts. Finally, copy-neutral LoH, the predominant alteration at 11p, produced little change in gene expression and was therefore not reliably detected. Independent validation against methylation array-derived copy number yielded a correlation of 0.88 for 1q. The RNA-derived arm scores performed comparably to inferCNV and CaSpER (*Supplementary Figure S6*), while the choice of reference tissue substantially influenced the accuracy of these methods. Ultimately, we show that using FK as the reference provided a cleaner baseline, reducing false-positive loss calls in copy-neutral chr arms to 14–17%, compared with 28–42% when postnatal or adjacent normal kidney was used (*Supplementary Figure S7*).

### 1q gain raises most genes on the arm, including MDM4 and MCL1

Of the 642 expressed genes on 1q, 457 (71%) were dosage-sensitive, showing higher expression in the 81 tumors with 1q gain than in the 71 without, and correlating with DNA copy number in both cohorts. In contrast, genes on 1p showed little change when analyzed in the same way (median LFC −0.08 versus +0.57 on 1q; **Figure 6 a**). Dosage-sensitive genes were distributed across the entire 1q arm rather than concentrated at 1q21 and were predominantly highly expressed housekeeping-like genes enriched for biosynthesis, RNA processing, and ubiquitination. Genes associated with cell identity and signaling were less responsive to copy number. Adjustment for tissue composition had little effect, with 455 of the 457 genes remaining dosage-sensitive. Gene-wise correlations with a leave-one-gene-out expression score closely matched those obtained using DNA copy number (r = 0.92 across genes), indicating that RNA expression alone can identify dosage-responsive genes when DNA copy-number measurements are unavailable. Among these genes, MDM4, a negative regulator of p53, closely tracked 1q copy number in both cohorts (ρ = 0.72 and 0.69), with expression increasing by 0.69 log₂ units in tumors with 1q gain. Similarly, the anti-apoptotic gene MCL1 showed strong dosage dependence (ρ = 0.66 and 0.60; +0.50 log₂ units; **Figure 6 b**). MCL1 amplification has previously been associated with increased sensitivity to MCL1 inhibition in myeloma cells^35^. When primary tumors were compared with FK using equal-sized resampled groups, MDM4 and MCL1 were expressed at FK levels, whereas TP53 and MDM2, were elevated (median LFC +0.84 and +0.75, respectively; **Figure 6 c**). Because most FHWT retain wild-type TP53^2^, increased MDM4 dosage provides a plausible mechanism by which 1q gain could attenuate p53-mediated responses without requiring TP53 mutation. To assess potential therapeutic relevance, we queried DGIdb for drugs targeting dosage-sensitive genes. Curated inhibitory drugs were identified for 36 genes, including 15 with approved inhibitors. These included PARP1 and the proteasome subunits PSMB4 and PSMD4, although no inhibitors targeting MDM4 or MCL1 were identified in the queried database.

**Figure 6.**
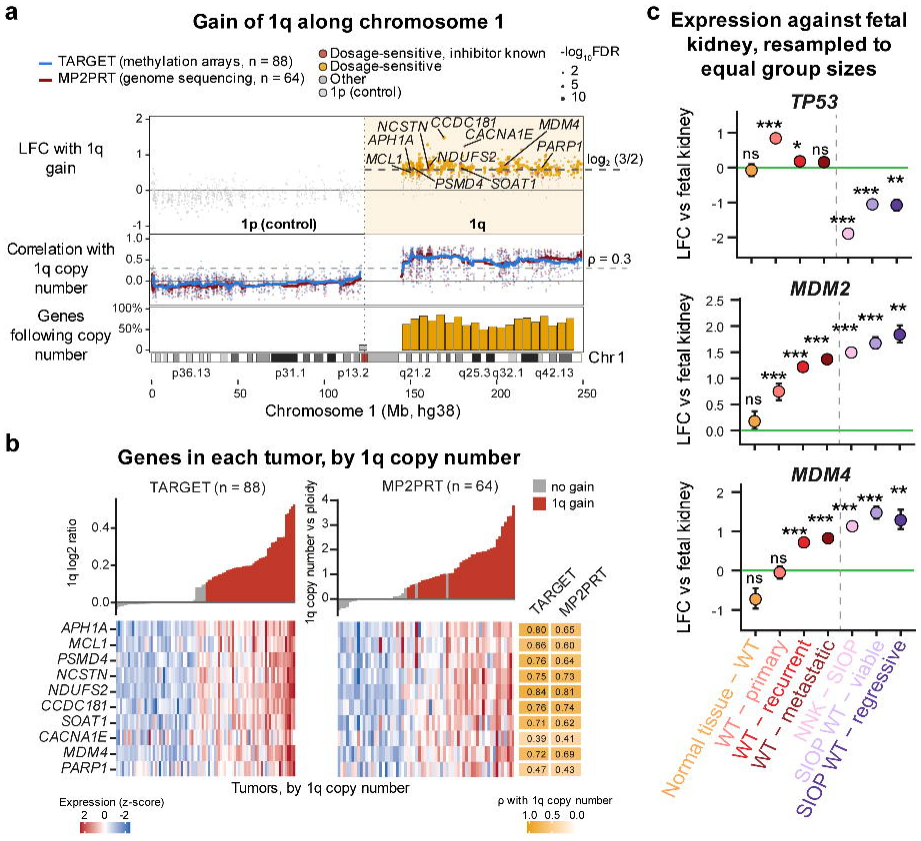
Chr 1q gain is associated with higher expression of most genes on the arm in WT. **(a)** Chr 1 expression profiles, with 1p as a control. **Top,** cohort-adjusted log2 fold change (LFC) for tumors with 1q gain versus tumors without 1q gain (limma, 152 tumors, 81 with gain by methylation array or Allele-Specific Copy number Analysis of Tumors, ASCAT). Point size represents −log₁₀ FDR. The dashed line marks log₂ (3/2), *i.e*., the expected increase from one extra copy in a pure diploid tumor. Dosage-sensitive genes (yellow) had higher expression with gain (FDR < 0.05) and Spearman ρ ≥ 0.3 with 1q copy number in both cohorts. Red marks dosage-sensitive genes with curated inhibitory drug interactions in DGIdb. Other 1q genes are dark gray and 1p genes light gray. *CCDC181* showed the largest increase. **Middle,** gene-level correlations in TARGET (methylation arrays, *n* = 88) and MP2PRT (whole-genome sequencing, *n* = 64), with 41-gene running medians and a dashed line at ρ = 0.3. **Bottom,** percentage of genes meeting both criteria in each 5-Mb bin on either arm. The dotted line marks the centromere above the hg38 cytobands. **(b)** Within-cohort expression z-scores for labeled 1q genes in chromosomal order, with tumors ordered by 1q copy number. Upper bars show methylation-array log₂ ratios in TARGET and ASCAT copy number relative to ploidy in MP2PRT. Red bars indicate 1q gain. The right panel shows gene-level Spearman ρ by cohort. **(c)** *TP53*, *MDM4*, *MDM2* expression (log₂[CPM + 1]) relative to FK (green line, *n* = 33) in COG adjacent normal kidney (*n* = 6) and primary, recurrent, and metastatic tumors (*n* = 94, 28, and 31), and in SIOP non-neoplastic kidney (NNK, *n* = 23) and viable and regressive tumors (*n* = 13 and 7). Points show median LFC and bars span the 2.5th–97.5th percentiles across 1,000 draws, with both groups matched to the smaller group size. Asterisks indicate Wilcoxon FDR < 0.05 in the same direction in ≥95% of draws, with Benjamini–Hochberg adjustment within each draw. Asterisk levels reflect the median FDR (* < 0.05, ** < 0.01, *** < 0.001).

### 1q gain, not fetal likeness predicts relapse in independent FHWT cohorts

In the TARGET cohort, primary tumors with greater fetal-likeness were associated with improved overall survival (hazard ratio [HR] 0.54–0.64 per SD increase across signatures; **Figure 2 d and e**), whereas the 1q expression score showed no significant association with survival (HR 1.19 per SD, P = 0.27). However, TARGET was used for signature discovery and was enriched for patients who experienced relapse, making independent validation essential. We therefore evaluated all predefined scores in 271 independent FHWT cases. Fetal-likeness scores showed little ability to predict relapse (AUC 0.54–0.57), with the best-performing signature ranking at only the 89th percentile of randomly generated signatures. In contrast, the 1q expression score was significantly associated with relapse after adjustment for disease stage (odds ratio [OR] 1.35 per SD, 95% CI 1.05–1.75; *Supplementary Figure S8*). Adding fetal-likeness to a model containing stage and 1q did not improve predictive performance. A fixed signature comprising the 10 genes most strongly associated with survival in TARGET showed modest predictive ability (AUC 0.59; stage-adjusted OR 1.41–1.48 per SD; *Supplementary Table S3)*. The protective genes in this signature were predominantly FK-associated genes whose expression was reduced in tumors, suggesting a possible relationship between retention of developmental programs and clinical outcome that requires validation in a third independent cohort.

## Discussion

Our findings demonstrate that the choice of reference tissue fundamentally determines what is interpreted as disease-specific biology. Compared with six adjacent normal kidneys from TARGET, FHWT exhibited a fivefold increase in differentially expressed genes than when compared with FK at the same sample size. Most of this excess reflected developmental programs shared by tumors and FK or mature renal functions not yet established during nephrogenesis. Neither represents malignant transformation. Referencing tumors to FK removes these confounding signals, revealing transcriptional changes that distinguish malignancy from normal development. This distinction extends beyond Wilms tumor. WT and renal hypodysplasia, one of the congenital anomalies of the kidney and urinary tract that are a leading cause of chronic kidney disease in children, can be read as opposite failures of the same developmental program ^36,37^: germline *SIX2* mutations leave kidneys small and maldeveloped ^38^, whereas *SIX1* and *SIX2* mutations in FHWT hold the tumor in a pre-induction progenitor state that keeps dividing ^39^, so tissue from either condition is best read against developing kidney. Adjacent NNK remains the conventional reference in kidney genomics, yet developmental reprogramming and dedifferentiation characterize diverse renal processes, including tubular injury, regeneration, and organoid maturation. In these settings, mature kidney comparisons risk misclassifying developmental states as disease-associated changes. The developmental appropriateness of the reference is therefore a biological consideration, not merely an analytical choice.

Nonetheless, mature kidney serves a complementary role in controlling technical and compositional variation. Differences between COG and SIOP tumors were dominated by cohort and library-preparation effects rather than treatment, with similar differences evident between their normal kidneys. Referencing tumors to cohort-matched normal kidney substantially reduced these effects, while subsequent FK comparisons distinguished normal tissue admixture from tumor-intrinsic changes. Treated tumors retained their fetal-reference signature but showed reduced proliferative and tumor-specific programs, consistent with preferential depletion of blastemal cells rather than chemotherapy-induced differentiation. This approach offers a generalizable framework for interpreting bulk kidney transcriptomes in which variable proportions of diseased and non-neoplastic tissue obscure biological differences.

Developmentally referenced transcriptomes also revealed clinically relevant genomic information. An RNA-derived chr 1q arm score closely tracked DNA copy number measured independently by sequencing and methylation arrays, increased from primary through recurrent and metastatic disease, and was associated with relapse in independent tumors. Conversely, whole-transcriptome fetal-likeness scores, although associated with survival in the discovery cohort, failed external validation. Given the established adverse prognostic significance of 1q gain, RNA-based detection could complement DNA-based risk stratification using routinely generated transcriptomic data. However, expression-based calls beyond the fetal reference range also captured partial or sub-clonal gains, requiring calibration before clinical implementation. Importantly, 1q gain produced widespread transcriptional dosage effects rather than selectively increasing a few candidate drivers. Among the affected genes were *MDM4* and *MCL1*, both encoding proteins targeted by inhibitors in clinical development. Increased *MDM4* dosage may represent a therapeutic vulnerability in tumors retaining wild-type *TP53*, although functional studies are needed to establish whether 1q-gained FHWT depends on this pathway.

Moreover, and importantly, developmental referencing changes the interpretation of tumor biology. Antigen-presentation genes appeared enriched relative to FK but remained below mature kidney expression levels, suggesting that their apparent enrichment partly reflects the immature immune environment of developing kidney rather than an intrinsically immune-rich tumor. Conversely, the loss of coordinated stromal, vascular, and epithelial maturation programs, together with the emergence of neural-like transcriptional features, represents a genuine departure from nephrogenesis. These distinctions have therapeutic implications. Conventional chemotherapy targets proliferative programs shared by malignant blastema and developing tissues, contributing to treatment efficacy but also toxicity in growing children. Distinguishing shared oncofetal programs from acquired tumor-specific changes could identify more selective therapeutic targets, although their safety must be established across developing and mature tissues.

Several limitations warrant consideration. All analyses used retrospective public datasets without experimental validation. FK, tumor, and normal kidney samples originated from different studies, making correction for data-source effects dependent on assumptions, particularly the alignment of normal kidney datasets to only six TARGET samples. Treatment was confounded with cohort and sequencing protocol, while normal-kidney calibration assumed comparable technical effects across tumor and normal tissue. Clinical validation was constrained by modest prognostic associations, relapse cohorts lacking survival data, and a small SIOP cohort (20 tumors) without follow-up. Although sex was recorded, analyses were not stratified by sex. Larger prospective cohorts with standardized profiling and longitudinal outcomes are needed.

Despite these limitations, our findings establish developmental referencing as a framework for distinguishing malignant transformation from normal tissue maturation. By resolving transcriptional changes obscured by mature kidney comparisons, this approach clarifies WT biology, recovers clinically relevant genomic signals, and prioritizes therapeutic vulnerabilities for investigation. More broadly, it challenges the assumption that anatomically matched adult tissue provides the most informative reference for kidney disease. Where disease involves developmental arrest, dedifferentiation, or reactivation of embryonic programs, the appropriate developmental baseline may be essential for distinguishing disease-specific mechanisms from normal tissue biology.

## References

1. Spreafico F, Fernandez C V, Brok J, et al. Wilms tumour. Nat Rev Dis Primers. 2021;7(1):75. doi:10.1038/s41572-021-00308-8

2. Treger TD, Chowdhury T, Pritchard-Jones K, Behjati S. The genetic changes of Wilms tumour. Nat Rev Nephrol. 2019;15(4):240–251. doi:10.1038/s41581-019-0112-0

3. Li CM, Guo M, Borczuk A, et al. Gene expression in Wilms’ tumor mimics the earliest committed stage in the metanephric mesenchymal-epithelial transition. American Journal of Pathology. 2002;160(6). doi:10.1016/S0002-9440(10)61166-2

4. Coorens THH, Treger TD, Al-Saadi R, et al. Embryonal precursors of Wilms tumor. Science (1979). 2019;366(6470). doi:10.1126/science.aax1323

5. Young MD, Mitchell TJ, Vieira Braga FA, et al. Single-cell transcriptomes from human kidneys reveal the cellular identity of renal tumors. Science (1979). 2018;361(6402):594 LP–599. doi:10.1126/science.aat1699

6. Adam M, Drake K, Pode-Shakked N, VandenHeuvel K, Potter S, Geller J. Single nuclei RNA-sequencing reveals transcriptional heterogeneity in the blastema of favorable histology Wilms tumor. JCI Insight. Published online 2026. doi:10.1172/jci.insight.188078

7. Dome JS, Graf N, Geller JI, et al. Advances in wilms tumor treatment and biology: Progress through international collaboration. Journal of Clinical Oncology. 2015;33(27). doi:10.1200/JCO.2015.62.1888

8. Brok J, Treger TD, Gooskens SL, van den Heuvel-Eibrink MM, Pritchard-Jones K. Biology and treatment of renal tumours in childhood. Eur J Cancer. 2016;68:179–195. 10.1016/j.ejca.2016.09.005

9. Sutton KS, Walz AL, Groenendijk A, et al. Remaining Challenges in the Treatment of Relapsed Wilms Tumor: Children’s Oncology Group and International Society of Paediatric Oncology Perspectives. Pediatr Blood Cancer. 2025;72(8). doi:10.1002/pbc.31790

10. Termuhlen AM, Tersak JM, Liu Q, et al. Twenty-five year follow-up of childhood Wilms tumor: a report from the Childhood Cancer Survivor Study. Pediatr Blood Cancer. 2011;57(7):1210–1216. doi:10.1002/pbc.23090

11. Chagtai T, Zill C, Dainese L, et al. Gain of 1q as a prognostic biomarker in Wilms Tumors (WTs) treated with preoperative chemotherapy in the International Society of Paediatric Oncology (SIOP) WT 2001 trial: A SIOP renal tumours biology consortium study. Journal of Clinical Oncology. 2016;34(26). doi:10.1200/JCO.2015.66.0001

12. Gratias EJ, Jennings LJ, Anderson JR, Dome JS, Grundy P, Perlman EJ. Gain of 1q is associated with inferior event-free and overall survival in patients with favorable histology Wilms tumor: A report from the Children’s Oncology Group. Cancer. 2013;119(21):3887–3894. 10.1002/cncr.28239

13. Grundy PE, Breslow NE, Li S, et al. Loss of Heterozygosity for Chromosomes 1p and 16q Is an Adverse Prognostic Factor in Favorable-Histology Wilms Tumor: A Report From the National Wilms Tumor Study Group. Journal of Clinical Oncology. 2005;23(29):7312–7321. doi:10.1200/JCO.2005.01.2799

14. Perlman EJ, Grundy PE, Anderson JR, et al. WT1 mutation and 11P15 loss of heterozygosity predict relapse in very low-risk Wilms tumors treated with surgery alone: A children’s oncology group study. Journal of Clinical Oncology. 2011;29(6). doi:10.1200/JCO.2010.31.5192

15. Oller A, Kemmeren P, Perotti D, et al. Systematic Review: Prognostic Molecular Biomarkers in Wilms Tumors. JCO Precis Oncol. 2026;10(5). doi:10.1200/po-25-01017

16. Vujanić GM, Gessler M, Ooms AHAG, et al. The UMBRELLA SIOP–RTSG 2016 Wilms tumour pathology and molecular biology protocol. Nat Rev Urol. 2018;15(11). doi:10.1038/s41585-018-0100-3

17. Patel AP, Tirosh I, Trombetta JJ, et al. Single-cell RNA-seq highlights intratumoral heterogeneity in primary glioblastoma. Science. 2014;344(6190):1396–1401. doi:10.1126/science.1254257

18. Serin Harmanci A, Harmanci AO, Zhou X. CaSpER identifies and visualizes CNV events by integrative analysis of single-cell or bulk RNA-sequencing data. Nat Commun. 2020;11(1):89. doi:10.1038/s41467-019-13779-x

19. Talevich E, Shain AH, Botton T, Bastian BC. CNVkit: Genome-Wide Copy Number Detection and Visualization from Targeted DNA Sequencing. PLoS Comput Biol. 2016;12(4). doi:10.1371/journal.pcbi.1004873

20. Newman AM, Steen CB, Liu CL, et al. Determining cell type abundance and expression from bulk tissues with digital cytometry. Nat Biotechnol. 2019;37(7). doi:10.1038/s41587-019-0114-2

21. Dekel B, Metsuyanim S, Schmidt-Ott KM, et al. Multiple imprinted and stemness genes provide a link between normal and tumor progenitor cells of the developing human kidney. Cancer Res. 2006;66(12). doi:10.1158/0008-5472.CAN-05-4528

22. Gadd S, Huff V, Huang CC, et al. Clinically relevant subsets identified by gene expression patterns support a revised ontogenic model of Wilms tumor: A Children’s Oncology Group study. Neoplasia (United States). 2012;14(8). doi:10.1593/neo.12714

23. Hendrikse LD, Haldipur P, Saulnier O, et al. Failure of human rhombic lip differentiation underlies medulloblastoma formation. Nature. 2022;609(7929). doi:10.1038/s41586-022-05215-w

24. Jansky S, Sharma AK, Körber V, et al. Single-cell transcriptomic analyses provide insights into the developmental origins of neuroblastoma. Nat Genet. 2021;53(5). doi:10.1038/s41588-021-00806-1

25. Kildisiute G, Kholosy WM, Young MD, et al. Tumor to normal single-cell mRNA comparisons reveal a pan-neuroblastoma cancer cell. Sci Adv. 2021;7(6). doi:10.1126/sciadv.abd3311

26. Cardoso-Moreira M, Halbert J, Valloton D, et al. Gene expression across mammalian organ development. Nature. 2019;571(7766):505–509. doi:10.1038/s41586-019-1338-5

27. Lindström NO, McMahon JA, Guo J, et al. Conserved and divergent features of human and mouse kidney organogenesis. Journal of the American Society of Nephrology. 2018;29(3). doi:10.1681/ASN.2017080887

28. Heath AP, Ferretti V, Agrawal S, et al. The NCI Genomic Data Commons. Nat Genet. 2021;53(3). doi:10.1038/s41588-021-00791-5

29. Barra J, Taverna F, Bong F, Ahmed I, Karakach TK. Error modelled gene expression analysis (EMOGEA) provides a superior overview of time course RNA-seq measurements and low count gene expression. Brief Bioinform. 2024;25(3). doi:10.1093/bib/bbae233

30. Saadat A, Cecere F, Rossetti F, et al. DNA Methylation and Transcriptomic Profiles of Wilms Tumour Reveal New Deregulated Genes and Epigenetic Processes Relevant for Tumour Stratification and Management. Int J Cancer. 2026;159(11). doi:10.1002/ijc.70680

31. Cannon M, Stevenson J, Stahl K, et al. DGIdb 5.0: rebuilding the drug-gene interaction database for precision medicineãnd drug discovery platforms. Nucleic Acids Res. 2024;52(D1). doi:10.1093/nar/gkad1040

32. Huang CC, Gadd S, Breslow N, et al. Predicting relapse in favorable histology wilms tumor using gene expression analysis: A report from the renal tumor committee of the children’s oncology group. Clinical Cancer Research. 2009;15(5). doi:10.1158/1078-0432.CCR-08-1030

33. Epping MT, Wang L, Edel MJ, Carlée L, Hernandez M, Bernards R. The human tumor antigen PRAME is a dominant repressor of retinoic acid receptor signaling. Cell. 2005;122(6). doi:10.1016/j.cell.2005.07.003

34. Mair K, Rossi C, Westhoff JH, et al. PRAME-Specific T-Cell Therapy in Advanced Pediatric Nephroblastoma. New England Journal of Medicine. 2026;395(7). doi:10.1056/nejmc2605154

35. Slomp A, Moesbergen LM, Gong JN, et al. Multiple myeloma with 1q21 amplification is highly sensitive to MCL-1 targeting. Blood Adv. 2019;3(24). doi:10.1182/bloodadvances.2019000702

36. Hohenstein P, Pritchard-Jones K, Charlton J. The yin and yang of kidney development and Wilms’ tumors. Genes Dev. 2015;29(5):467–482. doi:10.1101/gad.256396.114

37. Sanna-Cherchi S, Westland R, Ghiggeri GM, Gharavi AG. Genetic basis of human congenital anomalies of the kidney and urinary tract. Journal of Clinical Investigation. 2018;128(1). doi:10.1172/JCI95300

38. Weber S, Taylor JC, Winyard P, et al. SIX2 and BMP4 mutations associate with anomalous kidney development. Journal of the American Society of Nephrology. 2008;19(5). doi:10.1681/ASN.2006111282

39. Walz AL, Ooms A, Gadd S, et al. Recurrent DGCR8, DROSHA, and SIX Homeodomain Mutations in Favorable Histology Wilms Tumors. Cancer Cell. 2015;27(2). doi:10.1016/j.ccell.2015.01.003

