## Supplementayr Material for "A Fetal kidney reference separates tumor-specific from maturation-related expression and copy-number signals in favorable-histology Wilms tumor"

**This file includes:**

Supplementary Results

Supplementary Methods and Extended Methods

Supplementary Figures S1 to S9

Supplementary Tables S1 to S7

Supplementary Data S1 and S2 (legends; the data are separate CSV files)

Supplementary References

### Supplementary Results

#### ***Favorable-histology Wilms tumors sit at the earliest end of kidney development***

We first asked where FHWT lie relative to kidney development across the whole transcriptome. Human fetal kidney from two studies [1,2], a time course from 5 to 20 weeks post conception (wpc) with postnatal samples up to 8 years of age and nine samples at 9.5–21 wpc, was reprocessed from raw reads with the Genomic Data Commons (GDC) mRNA-seq pipeline that produced the tumor data of the TARGET and MP2PRT cohorts [3]. After correction for data source, principal component analysis (PCA) of the 2,000 most variable genes in 317 samples (Supplementary Table S1) placed fetal kidney ($n = 33$) between FHWT ($n = 153$) and normal kidney (adult, adjacent to the tumor and postnatal; n = 131) on the first component, which explains 55% of the variance (Figure 1a). Averaged over 16,291 genes, fetal kidney differed from the three tumor groups by 0.58–0.62 units of variance-stabilized expression (about 1.5-fold) and from normal kidney by 0.74, whereas tumors differed from normal kidney by 0.87–0.96 and from one another by only 0.16–0.27.

The first component is a maturation axis (Figure 1b). Within fetal kidney, scores rose with gestational age (Spearman $\rho = 0.87$, $P = 3 \times 10^{-11}$; $\rho = 0.90$ in the second study alone), from a median of −15 at 5–8 wpc to 7 at 17–21 wpc, and continued to rise through neonatal, infant and childhood kidney to the level of adjacent normal and adult kidney (median 38). FHWT lay at the early end of this axis and beyond it: primary, recurrent and metastatic tumors had median scores of −34, −32 and −28, and 86% of tumors scored below the earliest fetal sample. As gestation advanced, fetal kidney approached normal kidney (average difference 0.93 at 5–8 wpc and 0.61 at 17–21 wpc; $\rho = -0.84$) while moving only slightly away from the tumors (0.60 and 0.68; $\rho = 0.36$). The second component (7% of the variance) separated fetal kidney from both tumors and normal kidney, so fetal kidney also carries programs that FHWT do not share. Because each sample type comes from its own data sources, part of the distance between tumors and fetal kidney may reflect source, but the ordering of fetal kidney by age, which holds within each fetal study, cannot. FHWT therefore resemble kidney at the onset of nephrogenesis more than at any later stage, as expected of tumors that leave the developmental trajectory at its earliest stages rather than arresting at a later point of maturation.

#### ***Against fetal kidney, FHWT share a proliferative program but lack the organized tissue of the developing kidney***

Genes higher in fetal kidney than in all three tumor groups (985 genes) were enriched for extracellular matrix organization, blood-vessel morphogenesis, tissue morphogenesis, cell-junction assembly and epithelial cell differentiation, whereas genes higher in all three tumor groups (679 genes) were led by antigen processing and presentation, MHC class II assembly and adaptive immunity, with a neural-like signaling program of synapse organization and ion transport further down (Figure 2c; Supplementary Data S1). FHWT therefore exhibit structural components that are characterized by the lack the organized stroma, vasculature and maturing epithelium of the developing kidney. Because tumors are mostly blastema (median estimated fraction 0.46–0.69, against 0.19 in fetal kidney), we asked whether these differences only reflect composition (Supplementary Figure S1). After adjusting for six cellular compartment fractions (Blastema, endothelium, epithelia, stroma, etc.) estimated by the Digital Sorting Algorithm deconvolution method [4] , 61–68% of the fetal-higher and 73–82% of the tumor-higher genes remained differentially expressed, with the same themes. Stromal-predominant tumors, which contain more stroma than fetal kidney (median fraction 0.25 against 0.11), still lacked 86% of the fetal-higher genes, so the stroma of FHWT differs from fetal stroma in kind, not only in amount. Nor did the comparison depend on one study or on the batch correction: the second fetal study alone, without correction, recovered the direction of 87–89% of the differentially expressed genes and every key pathway (Supplementary Figure S2). A possible caveat to these observations is that the higher antigen presentation of tumors partly reflects the low expression of HLA genes in both fetal kidneys, and in metastases probably also immune cells of the host tissue.

#### ***Normal kidney separates pre-operative chemotherapy from cohort, protocol and admixture***

Treatment was confounded with cohort and library protocol. The first principal component (51% of the variance) separated the cohorts rather than tumors from kidney, and of 8041 genes that differed between SIOP and COG tumors, 5226 differed in the same direction between the cohorts’ normal kidneys (Supplementary Figure S3a and b), in the pattern of total-RNA against poly(A) libraries. Referenced to their own normal kidney, treated tumors kept the direction of the fetal-reference signature ($r = 0.81$ for fetal-higher and 0.53 for tumor-higher genes) but lay half as far from normal kidney (slope 0.48; Figure 4a). The fetal reference separates admixture from treatment effects because they move different genes. Treated tumors contained more normal kidney (median fraction 0.13 in viable and 0.25 in regressive tumors; Figure 4b). Beyond admixture and composition, the shared fetal–tumor program ($-0.26$ $\log_2$ units, $P = 9 \times 10^{-5}$) and the non-immune tumor-specific genes ($-1.12$, $P = 9 \times 10^{-36}$) were lower, and blastema fell from a median fraction of 0.66 to 0.08–0.16, consistent with cytotoxic loss of tumor cells. The apparent rise of fetal-specific genes did not survive adjustment for composition ($+0.28$, $P = 0.07$): it reflected stroma, not differentiation. Genome-wide, 2442 genes rose and 1239 fell with treatment; the fallen genes were led by chromosome segregation and DNA replication, the risen ones by adaptive immune and inflammatory responses (Supplementary Figure S3d and e). Within SIOP, where cohort and protocol are shared, regressive tumors differed from viable ones in 189 genes, mainly antigen-presentation, macrophage and lysosomal genes (*CIITA*, *CD74*, *PSAP*, *CTSD*). Only immune genes and admixture scaled with regression, so the other changes cannot be fully separated from cohort.

#### ***Savitzky-Golay positional analysis (Genome Crawler) recovers known chromosome-level expression changes in FHWT and separates them from tissue-level differences***

Beyond individual genes, we asked whether the differences between FHWT and fetal kidney exhibit spatial organization across the genome. The conventional gene-by-gene analyses as presented above overlook genomic position and may therefore miss coordinated expression changes affecting neighboring genes. Such changes may arise from chromosomal gains or losses or from regional co-regulations that produce modest but consistent shifts across multiple genes, which are difficult to detect individually. To identify these patterns, we developed *Genome Crawler*, which scans each chromosome (chr) using a 10 Mb sliding window advanced in 1 Mb increments. Within each window, a weighted Savitzky–Golay local polynomial is fitted to gene-level $\log_2$ fold changes as a function of genomic position. Statistical significance is assessed using a rotation-based gene-set test that preserves correlations among neighboring genes. Genomic regions are considered significant when they meet a false discovery rate (FDR) threshold of $< 0.05$ and exhibit a smoothed expression change of at least 0.25 $\log_2$ units. Each FHWT group and normal adult kidney were independently compared against fetal kidney, with normal kidney serving as a reference to distinguish tumor-associated alterations from broader developmental differences. To further characterize these regional changes, we calculated per-sample chr-arm scores, defined as the mean expression across each chr arm relative to fetal kidney. The distribution of these scores enabled us to distinguish alterations confined to subsets of tumors, consistent with potential copy-number changes, from shifts affecting the broader tumor population, which are more indicative of tissue-level transcriptional differences; Supplementary Figure S4 shows both on chromosome 7.

Where copy number had been measured, the arm scores tracked it closely. In 64 MP2PRT tumors with whole-genome sequencing, the Spearman correlation between arm score and copy number called by ASCAT was 0.90 for 1q, 0.81 for 1p, 0.79 for 7p and 0.71 for 16q, with a median of 0.71 across 41 arms (Supplementary Figure S5). This is about as close as the agreement between two copy-number callers applied to the same sequencing (median $\rho = 0.66$ between ASCAT and GATK4). The scores separated tumors with and without each change (area under the receiver operating characteristic curve [AUC] 0.97 for 1q gain, 1p loss and 16q loss, and 0.99 for 7p loss) and sequencing confirmed 7p loss in 8 of 64 tumors (12.5%), close to the 13% estimated from expression. Calls beyond the fetal kidney range were sensitive but over-called losses: they found every loss on 1p, 4p, 7p and 7q, but more than half of the tumors without a loss were also called low on 4p, 7p and 7q, the tissue-level shift described above. Copy-neutral loss of heterozygosity, the most common 11p event (30 of 64 tumors), lowered the 11p score only slightly, so expression reads 11p loss but not copy-neutral events. In 88 TARGET tumors with copy number inferred from methylation arrays, the correlation was 0.88 for 1q and 0.80 for 12q, and lower for losses. Given the same fetal reference, the arm scores were as accurate as inferCNV and the expression signal of CaSpER (median $\rho = 0.72$ vs. 0.75 and 0.71) and more accurate than CNVkit (0.54) [5–7] (Supplementary Figure S6). The reference set the copy-neutral baseline of these tools: with postnatal kidney from the same study or tumor-adjacent kidney as the reference, inferCNV and CaSpER called about twice as many false losses on copy-neutral arms (28–42% vs. 14–17% with fetal kidney), whereas the arm score, centered on each sample, separated losses from copy-neutral arms equally well with every reference (AUC 0.89–0.90) (Supplementary Figure S7).

The positional results also did not depend on the settings of the crawl. 1q was called with windows of 5 or 20 Mb, polynomial degree 0 or 3, a tapering kernel and gene-centered windows, covering 73–100% of the arm in tumors and 0–19% in normal kidney (see Extended Methods); the extent of smaller regions depended mainly on window size. Read against fetal kidney, a positional analysis of bulk expression therefore recovers the established chromosome-level change of FHWT, 1q gain, and its rise with progression, together with 16q changes and a 7p loss in about one in eight tumors, and it separates these from co-regulated gene clusters and tissue-level differences that also shift expression along the genome.

These findings establish the genome crawl as an expression-based approach for detecting chromosome-arm-level copy-number alterations, particularly (for FHWT) a 1q gain, using routinely generated transcriptomic data. This approach enables retrospective interrogation of expression-only cohorts for putative copy-number alterations while simultaneously revealing their transcriptional consequences within the same samples. Although complementary to, rather than a replacement for, DNA-based testing, and unable to detect copy-neutral loss of heterozygosity, the genome crawl offers a readily accessible framework for investigating chromosomal alterations of potential biological and clinical significance. Our Chr 7 analysis further demonstrates its utility in distinguishing broad, potentially copy-number-driven expression changes from localized transcriptional dysregulation, extending its application beyond established prognostic alterations to other genomic regions of interest.

##### ***Fetal-likeness is associated with overall survival in TARGET but does not predict relapse in independent cohorts***

We then asked whether tumors that remain closer to fetal kidney have a better outcome. Each TARGET primary tumor was scored by the mean expression of the fetal-higher genes of a signature minus that of its tumor-higher genes (a fetal-likeness score), and the score was related to overall survival in 82 patients with 33 deaths. Event-free survival was not informative, because the TARGET cohort was selected for relapse and 79 of the 82 patients had an event. More fetal-like tumors had better overall survival with every signature (hazard ratio [HR] 0.53–0.64 per SD), three of the four signatures remained significant after adjustment for stage, and deaths fell from 54–57% in the most tumor-like tertile to 15–26% in the most fetal-like (Figure 2d and e). Adjustment for tumor composition did not remove the association: with stage and the estimated blastema and stroma fractions as covariates, the hazard ratios were 0.59 for the recurrent signature ($P = 0.057$) and 0.74 for the primary signature ($P = 0.28$). In the same patients, the 1q expression score of Genome Crawler was not associated with overall survival (HR 1.19 per SD, $P = 0.27$), whereas every fetal-likeness score was (HR 1.56–1.88 per SD toward the tumor-like end), and the two were only weakly correlated ($r = 0.11$–$0.34$). This does not show that fetal-likeness is the better marker: TARGET is the cohort in which the fetal-likeness association was found, and 79 of its 82 patients relapsed, which leaves a relapse marker such as 1q gain little to discriminate. These genes and scores were chosen in the same small, relapse-selected cohort, so we tested them, exactly as specified, in independent tumors.

In 271 FHWT from two Children's Oncology Group series profiled on arrays [8,9], 84 of which relapsed, the fetal-likeness scores pointed in the same direction as in TARGET but did not predict relapse (area under the receiver operating characteristic curve [AUC] 0.54–0.57, every 95% confidence interval including 0.5) (Supplementary Figure S8a). The best signature ranked only at the 89th percentile of 1,000 random signatures of the same size (Supplementary Figure S8b), and none was significant after adjustment for series and stage (odds ratios 1.17–1.31 per SD). The cohort could detect a modest established risk factor: a 1q expression score gave an AUC of 0.57 and a stage-adjusted odds ratio of 1.35 per SD (95% CI 1.05–1.75), consistent with the association of 1q gain with relapse [10,11], and adding a fetal-likeness score to stage and 1q did not improve the model (likelihood-ratio $P = 0.20$–$0.27$) (Supplementary Figure S8c). Relapse in FHWT has resisted prediction from expression before, even by classifiers trained in these tumors [9]. Single genes behaved differently from whole signatures. None of the 10 strongest TARGET survival genes of the primary or recurrent signature predicted relapse on its own after correction for multiple testing, but their combined score, with the gene list and directions fixed before testing, did: AUC 0.59 (95% CI 0.52–0.66) and an odds ratio of 1.48 per SD adjusted for series and stage ($P = 0.005$) for the primary set, and 1.41 ($P = 0.012$) for the recurrent set, which shares 7 of its 10 genes (Supplementary Table S3). The score ranked above 97–98% of random sets of signature genes of the same size and predicted relapse about as well as the 1q score (AUC 0.59 vs. 0.57) and independently of it (odds ratio 1.42 after adjustment for 1q, $P = 0.015$). Its protective genes are fetal kidney genes that tumors have lost (*FMOD*, *BICC1*, *FZD1*, *COL4A5*, *COL4A6* and *CDH3*), and its adverse genes include the cytotoxic lymphocyte genes *GNLY* and *NKG7*. The effect is modest and was found after the whole-signature scores had failed, so it needs testing in a third cohort with the gene list frozen. Whole-signature fetal-likeness is therefore best regarded as a description of tumor biology rather than a prognostic score; what carries over to independent tumors is 1q gain and a small set of fetal differentiation and immune genes. Because the COG cohorts record relapse only, neither the fetal-likeness score nor the 10-gene score can yet be compared with 1q gain for survival in independent tumors.

In TARGET itself, individual genes added little. Only *SLC5A9*, a sodium-coupled sugar transporter higher in recurrent and metastatic tumors than in fetal kidney, reached an FDR below 0.10 (FDR 0.07; HR 1.98 per SD), and in a multivariate model with stage, sex and race, high *SLC5A9* expression remained associated with worse survival (HR 3.6, 95% CI 1.1–11.9) (Supplementary Figure S9).

#### ***1q gain raises the expression of most genes on the arm, including the p53 inhibitor MDM4 and the anti-apoptotic gene MCL1***

Although the 1q arm score revealed coordinated transcriptional upregulation, it did not establish which genes respond directly to increased DNA copy number. We therefore examined the relationship between expression and copy number for 642 expressed 1q genes, using matched DNA and RNA data from 88 TARGET tumors (methylation-derived copy number) and 64 MP2PRT tumors (whole-genome sequencing; *Supplementary Figure S5).* Across both cohorts, 81 tumors carried 1q gain and 71 did not. Using DNA copy number rather than the expression-derived arm score avoided circularity in identifying dosage-sensitive genes. Most 1q genes exhibited a clear dosage response (Figure 6a and b). Of the 642 genes, 457 (71%) were significantly upregulated in tumors with 1q gain (FDR $< 0.05$, adjusted for cohort) and correlated with copy number in both cohorts. Correlations were comparable between TARGET and MP2PRT (median Spearman $\rho = 0.51$ and 0.52, respectively), increasing to 0.58 when assessed against gene-specific copy number. The median expression increase associated with gain was 0.57 $\log_2$ units. Dosage-sensitive genes were distributed across the entire arm, comprising 69–75% of genes in its proximal, middle, and distal regions, rather than clustering at 1q21. Adjustment for blastemal and stromal cell fractions retained 455 of the 457 genes. Moreover, gene-wise correlations with a leave-one-gene-out expression score closely matched those obtained using DNA copy number (Pearson $r = 0.92$), indicating that expression-based measures can reliably identify dosage-responsive genes when copy-number data are unavailable.

Dosage sensitivity was associated with gene expression level and biological function. Dosage-sensitive genes were more highly expressed than other 1q genes (median 11.2 versus 8.8 VST units; $P = 2 \times 10^{-27}$) and enriched for biosynthesis, RNA processing, and protein ubiquitination. In contrast, dosage-insensitive genes were enriched for stress responses, circulatory and muscle-system processes, and G protein-coupled receptor signaling, including RGS5, NID1, and NES, suggesting stronger regulation by cellular identity and signaling than by gene dosage. Dosage-sensitive genes also accounted for the transcriptional elevation of 1q relative to fetal kidney, with a median $\log_2$ fold change of +0.45 in primary tumors, compared with −0.16 for dosage-insensitive genes.

Among the dosage-sensitive genes, two established cancer-associated targets were particularly notable (Figure 6b and c). *MDM4*, a negative regulator of p53, closely tracked 1q copy number ($\rho = 0.72$ in TARGET and 0.69 in MP2PRT) and increased by 0.69 $\log_2$ units in tumors with gain (FDR $= 6 \times 10^{-17}$). *MCL1*, an anti-apoptotic BCL2-family member at 1q21, showed a similar relationship ($\rho = 0.66$ and 0.60; +0.50 $\log_2$ units; FDR $= 1 \times 10^{-5}$). In multiple myeloma, 1q21 amplification increases MCL1 expression and sensitivity to MCL1 inhibition [12]. Because TP53 mutations in WT occur predominantly in anaplastic tumors[13], increased MDM4 dosage may provide an alternative mechanism for attenuating p53 activity in FHWT, where TP53 is generally wild-type.

To assess therapeutic tractability, we queried the Drug–Gene Interaction Database[14], which identified curated inhibitory compounds for 36 dosage-sensitive genes, including approved drugs targeting 15. Examples include *PARP1* (olaparib, niraparib), proteasome subunits *PSMB4* and *PSMD4* (bortezomib, carfilzomib), *FDPS* (zoledronic acid), and γ-secretase subunits *NCSTN* and *APH1A* (nirogacestat). Neither *MDM4* nor *MCL1* had an approved inhibitor listed; *MDM4* was linked only to the investigational MDM2/MDM4 inhibitor sulanemadlin, while *MCL1* had no database entry. Notably, *CACNA1E*, previously reported as focally amplified at 1q25.3 in FHWT that relapse [15], exhibited the largest expression increase associated with gain (+1.24 $\log_2$ units), exceeding that expected from a single additional copy. Its more modest correlation with arm-level copy number ($\rho$ = 0.39–0.41) suggests additional focal amplification in a subset of tumors.

These results indicate that 1q gain produces a broad gene-dosage effect, predominantly affecting highly expressed genes involved in fundamental cellular processes rather than a small set of candidate drivers. Expression-based analysis captures this dosage response and identifies potentially actionable genes, including MDM4 and MCL1, whose functional and therapeutic relevance in 1q-gained FHWT warrants further investigation.

### Supplementary Methods

#### Data

**Tumor RNA-seq.** Gene-level read counts of the TARGET-WT[16] and MP2PRT-WT projects were downloaded from the Genomic Data Commons (GDC) [3] with TCGAbiolinks (workflow “STAR - Counts”). The GDC mRNA-seq workflow aligns reads with STAR in two-pass mode to the GRCh38.d1.vd1 genome and counts uniquely mapped reads per gene with GENCODE v36 annotation; we used the unstranded counts. Only favorable-histology tumors were analyzed. Histology was taken from two independent sources, the GDC sample annotation and the histologic classification of the primary tumor in the TARGET clinical file. Both flagged the same 42 TARGET primary tumors as anaplastic, and these were removed. The remaining cohort comprised 94 primary, 28 recurrent and 31 metastatic tumors and 6 samples of normal kidney adjacent to a tumor (Supplementary Table S1). The 65 MP2PRT samples come from 52 patients, several of whom contributed a primary tumor together with a recurrence or metastasis.

**Mature kidney.** Gene read counts of the 115 kidney samples of GTEx v10 (104 cortex, 11 medulla) were obtained from the GTEx portal (RNA-SeQC, GENCODE v39) and matched to the GDC genes by Ensembl identifier without version; genes absent from GENCODE v39 were dropped. The combined matrix of tumors and GTEx kidney contains 16,291 genes.

**Developing kidney.** Two fetal kidney series were reprocessed from raw reads (Supplementary Table S4): the kidney samples of the E-MTAB-6814 organ-development time course study [1] and nine fetal kidneys of GSE100859 [2]. Reads were downloaded from the European Nucleotide Archive (PRJEB26969 and SRP111183), every file was checked against its md5 checksum, and reads were aligned and counted with a local implementation of the GDC mRNA-seq workflow: STAR 2.7.5c in two-pass mode, the GDC GRCh38.d1.vd1 index with GENCODE v36 annotation, the GDC alignment parameters, and gene counts from uniquely mapped reads. A median of 92% (E-MTAB-6814) and 89% (GSE100859) of reads mapped uniquely. Tumors, tumor-adjacent kidney and fetal kidney were therefore aligned, annotated and counted identically. For comparisons with tumors, we used the unstranded counts, the type in the GDC tumor files; for the developmental time course, whose libraries are compared only with each other, we used the reverse-strand counts of these reverse-stranded libraries. After removal of Ensembl versions and of the pseudoautosomal copies on chromosome Y, all 16,291 genes of the tumor matrix were present in the fetal data.

One E-MTAB-6814 sample labeled as 4-week kidney (ERR2598172) was not used, because its submission title identifies it as pooled kidney and testis. Five prenatal samples flagged as outliers by PCA (ERR2598113, ERR2598129, ERR2598130, ERR2598140 and ERR2598258) were excluded, leaving 24 prenatal samples at 5–20 weeks post conception (wpc). Together with the nine GSE100859 samples (9.5–21 wpc) they form the 33-sample fetal reference. The 10 postnatal E-MTAB-6814 samples (0 days to 8 years) were grouped with normal kidney; they share the protocol of the prenatal samples and link the time course to the other normal kidney samples in the correction for data source. Multivariate curve resolution [17] used 30 E-MTAB-6814 samples from 5 wpc to 7 months after birth: the 24 prenatal samples, three neonates and three infants. One 6-month infant whose profile was dominated by an immediate-early stress response was excluded, and the three samples from children aged 2–8 years were left out because they would dominate the time axis.

**Preprocessing of the combined data.** Counts of the 317 samples in Supplementary Table S1 other than GSE303967 were transformed with the variance-stabilizing transformation (VST) of DESeq2. Because every biological group comes from one or two data sources (fetal kidney from E-MTAB-6814 and GSE100859, mature kidney from GTEx, tumors from TARGET and MP2PRT), removing all differences between sources would also remove the biology. We therefore corrected for data source with limma’s removeBatchEffect with sample type in the design, so that source effects were estimated only within sample types shared by two sources, and coded the sources against TARGET, the largest cohort, whose values are unchanged. The E-MTAB-6814 effect was estimated from its 10 postnatal samples, which share the normal kidney type with GTEx and TARGET, and applied to all E-MTAB-6814 samples; the GSE100859 effect was estimated against the E-MTAB-6814 prenatal samples. After correction, the mean absolute difference between sources of the same sample type was at most 0.09 VST units (about 1.06-fold), whereas the difference between primary tumors and normal kidney was kept (0.96 units). Two filters then removed genes whose values reflect a single source. A gene was removed if its mean $\log_2(\mathrm{CPM} + 1)$ was below 1 in one source but above 5 in that source’s comparators (5 genes, absent from GTEx), or if TARGET tumor-adjacent kidney differed by more than 3 VST units, in the same direction, from both GTEx and the postnatal time course while these two agreed within 1 unit (58 genes: proximal tubule genes that are low in tumor-adjacent kidney, ribosomal-protein pseudogenes and IGF2). The remaining 16,228 genes were analyzed.

**Preprocessing of the developmental time course.** For multivariate curve resolution, the 39 E-MTAB-6814 kidney samples were restricted to GENCODE v36 protein-coding genes without the 13 mitochondrially encoded genes, which take a median of 5.2% (up to 54%) of the counts and would otherwise distort library sizes. Genes with more than 0.5 counts per million (CPM) in at least 20% of samples and more than 1 CPM in more than three samples were kept (15,527 genes) and normalized by trimmed mean of M-values (TMM). Prenatal samples were placed on the time axis at their age in wpc, and postnatal samples at 40 weeks plus their age in weeks. Where the time course is shown next to tumors (Figure 1d), expression is TMM-normalized $\log_2(\mathrm{CPM} + 1)$ computed separately in each source, without correction between sources, because developmental stage and data source are completely confounded.

**Copy number.** For MP2PRT-WT, open-access copy-number segments from tumor–normal whole-genome sequencing, called by ASCAT (allele-specific integer copy number) and GATK4 ($\log_2$ copy ratio), were downloaded from the GDC; 64 of the 65 MP2PRT tumors with RNA-seq (51 patients) had them. Segments were split at the hg38 centromeres, and arm-level copy number was the length-weighted mean relative to the tumor’s ploidy (ASCAT) or to its genome-wide median $\log_2$ ratio (GATK4). ASCAT called an arm gained or lost when more than half its length lay above or below the rounded ploidy, and copy-neutral loss of heterozygosity when more than half lay at the ploidy with a minor copy number of zero. The GDC holds no open-access copy number for TARGET-WT, so copy number of the 88 TARGET favorable-histology tumors with RNA-seq was inferred from their open-access Illumina HumanMethylation450 arrays (IDAT files) with conumee, after preprocessIllumina normalization, against 40 normal kidney arrays from TCGA-KIRC, and segments were summarized per arm (hg19) in the same way (Supplementary Table S5).

**Clinical data.** Overall survival, stage and histology of TARGET patients were taken from the TARGET-WT clinical files (discovery and validation sets). Survival analyses used the 82 favorable-histology primary tumors (33 deaths; stage I, 11; II, 34; III, 26; IV, 11). Event-free survival was not used, because TARGET-WT selected patients who relapsed and 79 of the 82 had an event. MP2PRT-WT records the time to death but no follow-up time for surviving patients, so MP2PRT tumors were not used in time-to-event analyses. The vital status and days to death attached to the GDC expression download were assigned to the wrong patients for 15 of the 65 MP2PRT samples; we replaced them with the GDC case records (queried 22 October 2026).

**Independent relapse cohorts.** Two Affymetrix HG-U133A series of favorable-histology tumors from NWTS-5 were obtained from GEO as deposited (Supplementary Table S5): GSE31403 [8], normalized by RMA, and GSE10320 [9], normalized by PDNN and enriched for relapse. The 20,931 probe sets common to both were kept. The 76 tumor identifiers present in both series were checked by correlating probe-centered profiles across series; tumors whose arrays did not match, and shared tumors with discordant relapse status, were excluded, and the remaining shared tumors were counted once, from GSE31403, which records stage. The combined cohort comprised 271 tumors with 84 relapses. Probe sets were mapped to genes with hgu133a.db, keeping for each gene the probe set with the highest mean expression (12,569 genes), and each gene was z-scored within its series. These cohorts record relapse but no follow-up time.

**Single-nucleus RNA-seq and drug–gene interactions.** Single-nucleus RNA-seq of Wilms tumors from the Single-cell Pediatric Cancer Atlas (ScPCA project SCPCP000006; 39 libraries, 21 of favorable histology) was used as processed by ScPCA (spliced counts). The nuclei of each library were clustered (Louvain clustering of a 20-nearest-neighbor graph on the ScPCA principal components), each cluster was assigned to blastema, epithelium, stroma, immune cells, endothelium or mature kidney by curated marker signatures, and counts were summed per compartment into pseudobulk profiles (CPM). Markers of mature kidney cell types came from single-nucleus RNA-seq of adult kidney (GSE121862). Drug–gene interactions were retrieved from the Drug–Gene Interaction Database (DGIdb 5, GraphQL API, queried 4 November 2026).

#### ***Developmental programs (EMOGEA)***

Developmental expression programs were resolved from the E-MTAB-6814 kidney time course (30 samples, 5 wpc to 7 months after birth; see Data) with EMOGEA [17]. EMOGEA decomposes the genes × samples matrix by multivariate curve resolution (MCR) into a few non-negative temporal profiles and the gene loadings on them; we used its non-weighted form on the TMM-normalized CPM (linear scale) of 15,526 genes. MCR was fitted by alternating least squares from a SIMPLISMA initialization, which is deterministic, with a convergence tolerance of $10^{-5}$ and at most 1,000 iterations. Four components were kept. With five, one component was carried by a single 19-wpc sample, and keeping the 6-month infant with a stress response gave that sample a component of its own and displaced the stromal program. Each profile was scaled to unit length, and profiles were numbered by the age at the maximum of a B-spline fit (6 df), so that the numbering follows development. Genes were ranked within each profile by their cosine similarity with it.

For pathway analysis, each gene was assigned to the profile it matched best. The 200 best-matching genes of each profile were tested for over-representation of GO biological processes, Reactome pathways and MSigDB Hallmark sets against all MCR genes. A term was counted as unique to a profile when its false discovery rate (FDR) was below 0.05 there and its $P$ value was at least 0.05 in every other profile. Classical nephrogenesis regulators (*SIX2*, *EYA1*, *OSR1*, *GDNF*, *WT1*, *PAX2* and *LHX1*) are expressed by few cells, so their bulk profiles are noisy and they never reach a top-200 set. Curated nephrogenesis gene sets were therefore tested by gene set enrichment analysis (GSEA) on all genes, ranked by specificity for each profile: the gene’s cosine with that profile minus its best cosine with any other profile. In sensitivity analyses, the MCR was rerun with three or five components and with the GSE100859 samples added after correction for data set with ComBat-seq.

#### ***Differential expression against fetal kidney***

Each tumor group and normal kidney was compared with the 33 fetal kidney samples in a two-group limma-voom model that contained only those two groups. The model was fitted to the source-corrected expression used throughout ($2^{\mathrm{VST}}$, quantile-normalized by voom), with empirical Bayes moderation and Benjamini–Hochberg adjustment. A gene was called differentially expressed when its adjusted $P$ was below 0.05 and its fold change was at least 2 ($|\log_2 \mathrm{FC}| > 1$). Fold changes are the group relative to fetal kidney, so positive values mean higher in the group. Separate two-group fits keep each comparison self-contained, so that the variance estimates are not influenced by unrelated groups.

**Balancing group sizes.** The groups differ greatly in size. Recurrent ($n = 28$) and metastatic ($n = 31$) tumors are close in size to the fetal reference ($n = 33$) and were compared with it directly. Primary tumors ($n = 94$) and normal kidney (n = 131) are three to four times larger. In such an unbalanced design, the larger group dominates the variance estimates. It also gives that comparison more power, so more genes are called for reasons of sample size alone, and gene counts cannot be compared across groups. For these two groups, 33 samples were therefore drawn at random without replacement, as many as in the reference, and each draw was compared with all 33 fetal samples. This was repeated 100 times with a fixed random seed. A gene was a consensus differentially expressed gene if it was called in the same direction in at least 95 of the 100 draws, and its fold change and adjusted $P$ are the medians across draws. Every comparison thus rests on about 33 samples per group, and the consensus requirement keeps only genes whose call does not depend on which samples were drawn.

Genes differentially expressed in the same direction against all three tumor groups formed the shared signature (985 fetal-higher and 679 tumor-higher genes; Supplementary Data S1); no shared gene changed direction between comparisons. Each gene set was tested for enrichment of GO biological processes with clusterProfiler, against all 16,228 tested genes (adjusted $P < 0.05$). For display, terms that shared at least

50% of their genes with a term already shown were skipped. Two sensitivity analyses were run. Composition was controlled by adding six deconvolved compartment fractions as covariates and by comparing primary tumors of each histotype with fetal kidney. The choice of reference was tested by repeating the comparisons with each fetal series alone (Supplementary Figures S1 and S2).

#### ***Genome Crawler***

Genome Crawler smooths gene-level fold changes along the genome and tests windows of neighboring genes as sets, so that the small, coordinated shifts produced by copy-number changes can be detected and told apart from tissue differences (see Extended Methods). Its input is the source-corrected VST expression. Genes on chromosome Y or the mitochondrial genome, genes without coordinates and genes with mean VST below 6 in both groups were excluded, leaving 14,922–15,076 genes per comparison. For each tumor group and for normal kidney, a two-group limma-trend fit against the 33 fetal kidney samples, using all samples of the group, gave each gene’s $\log_2$ fold change and moderated standard error. The standard error was floored at its 5th percentile.

Genes were ordered by chromosome (1–22, X) and midpoint (GENCODE v36, hg38), and a 10-Mb window was moved along each chromosome in 1-Mb steps, skipping windows with fewer than 10 genes (about 2,830 per comparison). In each window, a polynomial of degree 2 was fitted to the gene fold changes against position by weighted least squares, with weights equal to the inverse squared standard errors. This is a Savitzky–Golay filter generalized to unevenly spaced genes, and its value at the window center is the smoothed fold change. Where the center had fewer than two genes on one side (chromosome ends, centromeres and gene deserts), a weighted mean replaced the polynomial to avoid extrapolation.

Neighboring genes are correlated across samples, so significance was assessed with limma’s rotation gene-set test, fry, applied to the window’s genes, which preserves the correlation between genes. A window was called when three conditions held: its false discovery rate was below 0.05, its smoothed fold change was at least 0.25 $\log_2$ units, and the two agreed in direction. The effect-size threshold separates real regional shifts from very small ones that fry detects at these sample sizes. Overlapping significant windows with the same direction were merged into regions. Chromosome arms, split at the hg38 centromeres, were tested in the same way with a threshold of 0.125 $\log_2$ units.

To resolve changes present in only some tumors, every sample was scored for every arm. Each gene was expressed relative to its median in fetal kidney (for fetal samples, the median of the other 32), each sample was centered on its genome-wide median, and the values were averaged over the arm. A score more than 3 SD from the fetal kidney mean was called high or low, and 7p loss was called at a 7p score below −0.5. Settings were tested by changing the window (5 or 20 Mb), the polynomial degree (0 or 3), the kernel (tricube) and the window centers (one per gene). The 1q result held under every setting (Supplementary Table S6).

#### ***Dosage-sensitive genes on 1q***

This analysis used the source-corrected VST expression of the 153 FHWT and the 642 genes on 1q (distal to the centromere at 123.4 Mb, hg38) that enter the arm scores of Genome Crawler (mean VST $\geq$ 6). 1q copy number was the arm-level $\log_2$ ratio from methylation arrays for 88 TARGET tumors, with the gene-level $\log_2$ ratio at each gene’s own locus (hg19), and the ASCAT copy number relative to ploidy for 64 MP2PRT tumors (see Copy number). A tumor was classed as 1q-gained when the array $\log_2$ ratio exceeded 0.1 (TARGET, 44 of 88) or ASCAT called a gain (MP2PRT, 37 of 64).

For each gene we computed Spearman correlations of expression with 1q copy number in each cohort, with the gene’s own copy number in TARGET, and with a leave-one-gene-out 1q score (the arm score recomputed without that gene, all 153 tumors). The effect of gain was estimated with limma-trend on all genes of the 152 tumors with copy number, with cohort and gain in the design; *P values* were adjusted genome-wide by the Benjamini–Hochberg method, and a second model added the blastemal and stromal fractions from deconvolution. A gene was dosage-sensitive when its gain effect was positive with FDR $<$

0.05 and its correlation with 1q copy number was at least 0.3 in both cohorts. GO biological processes of dosage-sensitive and other 1q genes were tested with clusterProfiler against all 642 genes. Dosage-sensitive genes were queried in DGIdb 5 (queried 18 November 2026) with the criteria used for druggable targets (inhibitory interactions supported by a curated mechanism-of-action source); interactions without a stated type were not counted.

### Extended Methods

#### Genome Crawler: positional differential expression

##### Rationale

Gene-by-gene differential expression finds thousands of genes that differ between fetal kidney and FHWT, but it does not ask whether those differences are organized by position along the genome. FHWT carry recurrent arm-level copy-number changes, such as 1q gain and 1p and 16q loss, and a copy-number change shifts the expression of most genes on the affected arm by a modest, similar amount. Such shifts are small for each gene and easily missed one gene at a time, but they become visible when neighboring genes are pooled. A positional analysis also finds clusters of co-regulated genes, such as the HLA region on 6p, which must then be told apart from copy-number effects. Genome Crawler therefore smooths gene-level fold changes along the genome with a Savitzky–Golay filter [18], tests windows of neighboring genes as sets, and scores every sample for every chromosome arm.

A Savitzky–Golay filter fits a low-degree polynomial to the points in a moving window and takes the fitted value at the window center. Compared with a moving average, it follows the shape of the signal, for example the edge of a gained arm, with less flattening, and it also gives the local slope.

##### Input data and genes

Genome Crawler uses the expression matrix described in *Materials and Methods*: variance-stabilized (VST) expression of 317 samples after correction for data source, with fetal kidney ($n = 33$) as the reference and primary ($n = 94$), recurrent ($n = 28$) and metastatic ($n = 31$) FHWT and normal kidney (n = 131) as the groups compared with it. Of the 16,291 genes, the 63 removed by the artifact filters and 17 on chromosome Y, on the mitochondrial genome or without coordinates were excluded. Within each comparison, genes with mean VST below 6 in both groups were dropped as too lowly expressed, leaving 14,922–15,076 genes. Gene coordinates are the GENCODE v36 (hg38) midpoints.

##### Gene-level fit

For each comparison, a two-group linear model was fitted to the fetal kidney samples and all samples of the group with limma, using an abundance-dependent prior for the gene variances (limma-trend) [19,20]. Unlike the gene-level differential expression analysis, the larger groups were not resampled to the size of the reference, because the crawl pools many genes and benefits from the full sample size. For gene $g$, the $\log_2$ fold change $y_g$ (group minus fetal kidney) has standard error

$$s_g = \tilde{s}_g \, u_g,$$

where $\tilde{s}_g^2$ is the moderated (posterior) residual variance and $u_g$ the unscaled standard deviation of the coefficient. To keep any one gene with a very small standard error from dominating a window, $s_g$ was floored at its 5th percentile across genes.

##### The crawl

Genes were ordered by chromosome (1–22, X) and by midpoint. A window of width $W = 10$ Mb was moved along each chromosome in 1-Mb steps, and windows with fewer than 10 genes were skipped, giving about 2,830 windows per comparison. For a window centered at $c$, the position of each gene in it was scaled to $t_g = (x_g - c)/(W/2) \in [-1,1]$, and a polynomial of degree $d = 2$ was fitted by weighted least squares:

$$y_g = \sum_{k=0}^{d} \beta_k\, t_g^k + \varepsilon_g, \qquad w_g = \frac{1}{s_g^2}.$$

With $X$ the matrix of powers $t_g^k$ and $\mathbf{W} = \mathrm{diag}(w_g)$, the estimate is $\hat{\beta} = (X^\top \mathbf{W} X)^{-1} X^\top \mathbf{W} y$. The smoothed (SG) $\log_2$ fold change at the window center is $\hat{\beta}_0$, and $\hat{\beta}_1$ is the regional slope.

The classical Savitzky–Golay filter uses a fixed table of convolution weights, which assumes evenly spaced points. Genes are unevenly spaced, so the least-squares problem was solved in every window; for evenly spaced and equally weighted points, the two are identical.

**Edges and gaps.** Where the window center had fewer than two genes on one side, at chromosome ends, centromeres and large gene deserts, the polynomial would extrapolate across a gene-free gap. A first implementation produced fitted values of up to 112 $\log_2$ units at such positions. At these centers the fit was therefore reduced to degree 0, a precision-weighted mean. The degree was also lowered whenever the design matrix was numerically singular.

**Variance of the smoothed estimate.** The variance of $\hat{\beta}$ was estimated with an estimator that uses the gene-level variances, $V = A^{-1} X^\top \mathrm{diag}(w_g^2 s_g^2) X A^{-1}$ with $A = X^\top \mathbf{W} X$. It was inflated by a quasi-likelihood dispersion factor for gene-to-gene heterogeneity beyond the sampling error,

$$\varphi = \max\left\{1, \frac{1}{n-d-1} \sum_g \frac{r_g^2}{s_g^2}\right\},$$

where $r_g$ are the residuals of the fit and $n$ the number of genes in the window, so that $\mathrm{SE}(\hat{\beta}_0) = \sqrt{\varphi V_{11}}$. The resulting $z$-test treats genes as independent. It was used only to screen windows and not for inference.

#### Inference

Neighboring genes are correlated across samples, through copy number or shared regulation, so a test that treats them as independent overstates significance. The inferential test was therefore a rotation gene-set test (fry) [21,22], with the window’s genes as the set, applied to the same two-group design as the gene-level fit. A window was called significant only if three conditions held:

- fry false discovery rate (FDR, Benjamini–Hochberg across the windows of a comparison) below 0.05;
- an SG $\log_2$ fold change of at least 0.25 in absolute value;
- the same direction for fry and the SG estimate.

The effect-size threshold is needed because, with 61–164 samples per comparison, fry detects very small coordinated shifts. For example, normal kidney differs from fetal kidney on 1p by −0.004 $\log_2$ units with an FDR of $4 \times 10^{-12}$. The threshold of 0.25 $\log_2$ units (about 19%) separates meaningful regional shifts from statistically detectable but trivial ones. For comparison, a single-copy gain in a pure diploid tumor would raise expression by up to 0.58 $\log_2$ units, and by less in a tumor sample that also contains non-tumor cells.

Significant windows that overlapped on the same chromosome in the same direction were merged into regions. For each region we recorded:

- its genes;
- the smallest fry FDR;
- the peak SG $\log_2$ fold change;
- the five genes with the largest fold changes in the region’s direction.

#### Notes on the rotation gene-set test

**What it tests.** A rotation gene-set test asks whether a set of genes, taken together, differs between two groups of samples. Here the set is every gene in one 10-Mb window or on one chromosome arm, and the two groups are fetal kidney and a tumor group or normal kidney. fry is the fast version of this test in limma.

**Why genes are tested as a set.** A copy-number change shifts many neighboring genes by a small amount each. A single gene that moves 0.2 $\log_2$ units is easily missed, but 200 genes on an arm that all move the same way are strong evidence of a change.

**Why neighboring genes need care.** Genes close together on a chromosome tend to rise and fall together across samples, for example because some tumors carry an extra or a missing copy of that stretch. A test that treats them as independent, like the screening $P$ value of the smoothing step, counts 200 correlated genes as 200 independent pieces of evidence. A valid test must keep the correlation between genes.

**How rotation keeps the correlation.** Rotation is a relative of a permutation test, which shuffles sample labels to see what results look like when there is no real difference between groups.

1. The linear model is fitted, and the data of each gene are split by a QR decomposition of the design into the component that carries the group effect and the residual components.

2. Under the null hypothesis of no group effect, these components are exchangeable, so the null distribution is generated by applying the same random rotation to every gene of the set. A rotation mixes the residual information across samples but leaves the correlation between genes exactly as it was.

3. Each rotation gives a data set with the same gene-to-gene correlation as the real data but no group difference. The set statistic, the mean of the genes’ moderated $t$-statistics, is computed for the real data and for each rotation, and its rank among the rotations gives the $P$ value.

Unlike label permutation, rotation works with any linear model and with small groups. The original method, ROAST [21], draws a finite number of random rotations. fry [22] computes the limit for infinitely many rotations analytically; the result is exact when the genes in the set have equal residual variances and a close approximation otherwise. This makes it fast enough for about 2,830 windows in each of four comparisons and allows it to report very small $P$ values accurately.

**Self-contained, not competitive.** fry asks whether the genes in a set are changed at all, not whether they are changed more than genes elsewhere in the genome. That suits a positional analysis, because a gained arm should be detected even if other parts of the genome also differ.

**What is reported.** For each window or arm, fry reports:

- the direction in which the set mostly moves;
- the $P$ value and FDR for a coordinated change in that direction, which were used for the calls above;
- a “mixed” $P$ value for genes that change in either direction, even if some rise and some fall, which was recorded but not used for calls.

#### Chromosome arms

Genes were assigned to p or q arms using the hg38 centromere midpoints of the UCSC centromere track. For each arm and comparison we computed the mean, median and precision-weighted mean of the gene $\log_2$ fold changes and a fry test on all genes of the arm. An arm was called when its fry FDR was below 0.05 and its weighted mean $\log_2$ fold change was at least 0.125 in absolute value, half the window threshold, because an arm averages over many more genes.

#### Per-sample arm scores

The crawl compares group means. A copy-number change present in some tumors produces a modest shift of the group mean and a distinct tail of samples, whereas a tissue difference shifts all samples together. To tell the two apart, every sample was scored for every arm. For gene $g$ and sample $i$ with expression $e_{gi}$, let $m_g$ be the median of gene $g$ in fetal kidney; for a fetal kidney sample, the median of the other 32, so that no fetal sample is compared with itself. The arm score of sample $i$ for arm $A$ is

$$a_{iA} = \frac{1}{|A|} \sum_{g \in A} \left[ \left( e_{gi} - m_g \right) - \underset{g'}{\mathrm{median}} \left( e_{g'i} - m_{g'} \right) \right],$$

the mean over the arm’s genes after centering each sample on its genome-wide median. A sample was called above (“High”) or below (“Low”) the fetal kidney range when its score lay more than 3 SD from the fetal kidney mean. Fetal kidney samples are homogeneous, so this range is narrow, and the calls mark departure from fetal kidney rather than copy-number status. These scores were compared with whole-genome sequencing and methylation-array copy number (Supplementary Figures S5–S7).

To assess the influence of tumor composition, the arm scores of the 153 tumors were correlated (Spearman) with the compartment fractions estimated by deconvolution. Most arm scores fall slightly as blastema content rises (median $\rho = -0.34$ across 41 arms). 1q is among the least affected arms ($\rho = -0.14$). Blastema, stroma and mature-kidney fractions together explain about 1% of the variance of the 1q score in primary tumors.

#### Per-sample genome profiles

For per-sample views along the genome, the centered values $\left( e_{gi} - m_g \right)$ were smoothed in 10-Mb windows evaluated every 2 Mb. Because the smoothed value is linear in the gene values, one smoothing matrix gives the profiles of all samples at once. Single samples are much noisier than group means, so values were capped at ±2, and genes were weighted by the inverse of their variance across samples, so that genes that vary with immune or stromal content count less. Degree 0 (a weighted moving mean) was used instead of degree 2. Taking the spread of the fetal kidney samples as noise, a moving mean separated tumors with high and low 1q scores by 5.0 noise SDs and a degree-2 polynomial by 3.8: the 1q contrast was the same, but the polynomial added noise. The group-level crawl keeps degree 2, because there averaging over samples makes noise small and following the shape of the signal matters more.

#### Chromosome 7 and 7p loss

Chromosome 7 carried the deepest dips of the crawl, so it was analyzed in detail. Genome crawler allows users to make calls to examine any chromosome in detail.

- **Regions.** Down regions on chromosome 7 were merged across the three tumor comparisons and kept where at least two comparisons agreed; gaps under 2 Mb were joined.
- **Broad or focal.** For each region, the mean gene $\log_2$ fold change and the fraction of genes below zero were compared with and without the region’s five most negative genes.
- **Clustering.** Strongly lower genes (mean tumor $\log_2$ fold change below −1.5) were tested for clustering along each chromosome. Their mean distance to the nearest such gene was compared with 2,000 random relabelings of the genes on the same chromosome.
- **Lineage.** Genes were annotated with the adult kidney cell type they mark (single-nucleus RNA-seq, GSE121862) [23], their expression in Wilms tumor single-nucleus compartments, and their correlation with blastema and stroma fractions.
- **7p loss.** Tumors with a 7p arm score below −0.5 were compared with the other tumors with limma-trend, adjusted for tumor group. The comparison was repeated with blastema fraction as a

covariate and with a stricter cut-off of −0.8. Co-occurrence with a 7q score above the fetal range, and with 1q, 16q and 11p calls, was tested with Fisher’s exact test.

#### Sensitivity analysis

To test the parametric sensitivity of Genome Crawler, the crawl was rerun with one parameter changed at a time:

- window of 5 or 20 Mb;
- polynomial degree 0 (weighted moving mean) or 3;
- a tricube kernel, with weights tapering toward the window edges as in LOESS;
- windows centered on every gene, the literal Savitzky–Golay scheme.

Each run was compared with the main run in three ways:

- the correlation of the SG curves at the genes;
- the overlap (Jaccard index, in base pairs) of significant regions in each direction;
- the fraction of 1q covered by regions higher in the group.

The 1q result held under every setting (Supplementary Table S6). The extent of smaller regions depends mainly on window size, which sets the scale of features the crawl can resolve. A 5-Mb window finds more small clusters (169–221 regions) and a 20-Mb window merges them into fewer, broader ones (40–60). A moving mean flattens peaks and finds fewer regions (54–78). Degree 3, the tricube kernel and gene-centered windows changed little. The 10-Mb, degree-2 window is a compromise suited to arm-level changes; narrower features should be checked at 5 Mb. All parameters are listed in Supplementary Table S7.

#### Implementation

Genome Crawler is implemented in R (scripts 06–08 of the analysis pipeline) with limma for the gene-level fit and the fry test, and circlize [24] for circular genome plots. A run of all four comparisons, including the sensitivity analysis, takes about 3 minutes on a laptop.

### Supplementary Figures

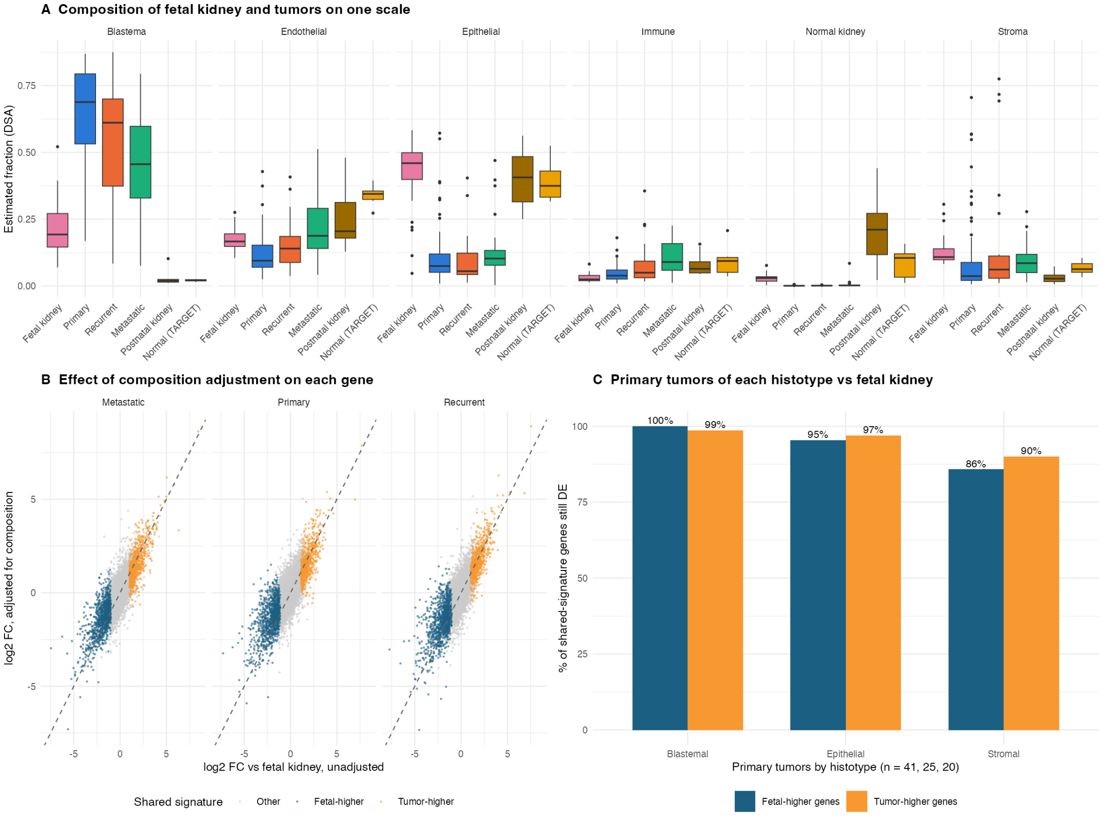


**Supplementary Figure S1.** Composition control of the comparison between FHWT and fetal kidney. (*A*) Estimated fractions of six compartments (marker-based deconvolution: blastema, endothelium, epithelium, immune cells, mature kidney and stroma) in fetal kidney ($n = 33$), primary ($n = 94$), recurrent ($n = 28$) and metastatic ($n = 31$) tumors, postnatal kidney ($n = 10$) and TARGET kidney adjacent to the tumor ($n = 6$), all deconvolved together. (*B*) log2 fold change of each gene against fetal kidney without ($x$) and with ($y$) the compartment fractions as covariates, for each tumor group; blue and orange, fetal-higher and tumor-higher genes of the shared signature (genes differentially expressed in the same direction against all three tumor groups). After adjustment, 61–68% of the fetal-higher and 73–82% of the tumor-higher genes remain differentially expressed (fold-change correlation $r = 0.79–0.83$). (*C*) Share of the shared-signature genes still differentially expressed when primary tumors of each histotype (blastemal $n = 41$, epithelial $n = 25$, stromal $n = 20$) are compared with fetal kidney. Stromal tumors contain more stroma than fetal kidney (median fraction 0.25 vs. 0.11) yet still lack 86% of the fetal-higher genes.

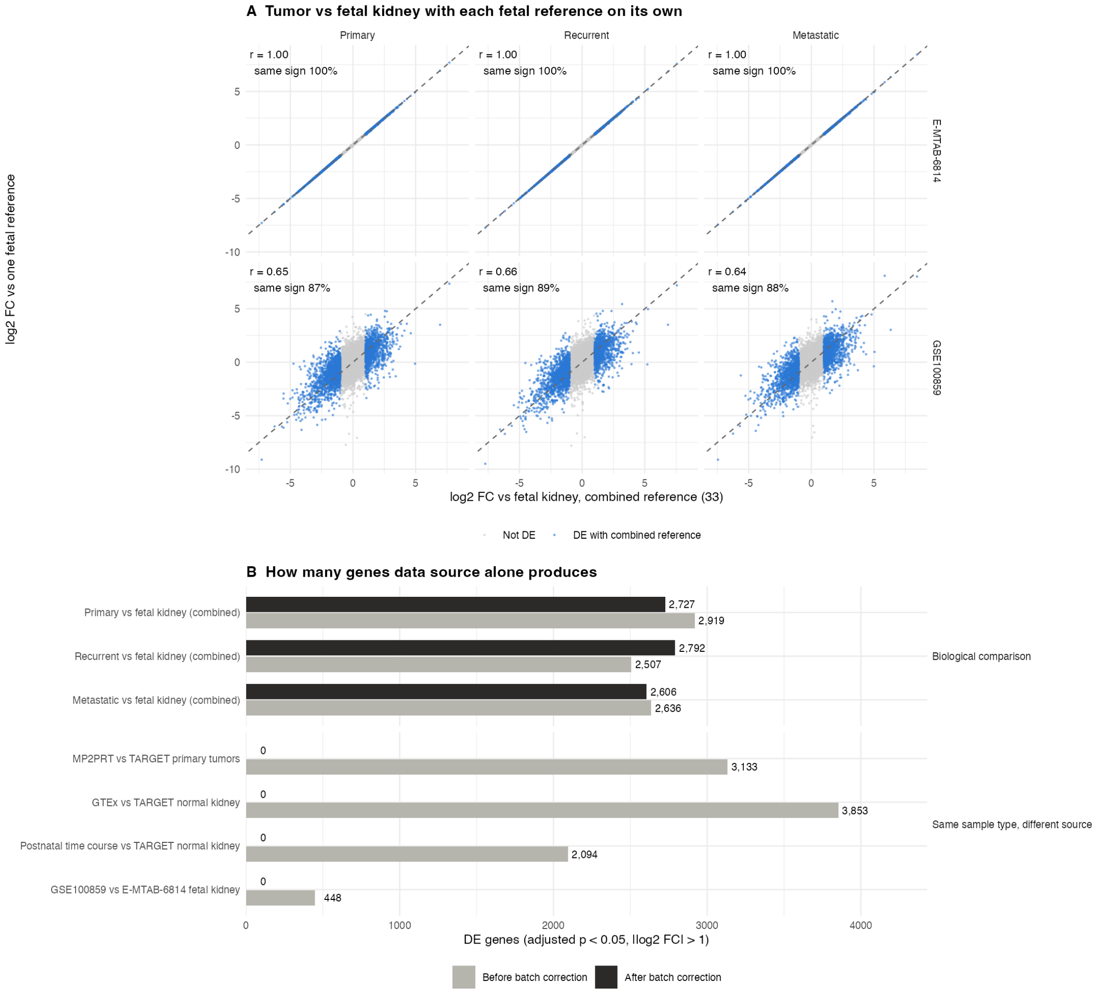


**Supplementary Figure S2.** Robustness of the comparison between FHWT and fetal kidney to the fetal reference and to the batch correction. (*A*) log2 fold change of each gene, tumor group vs. fetal kidney, with the combined reference ($x$) and with one fetal reference ($y$): E-MTAB-6814 alone (*Top*; corrected through its postnatal samples) and GSE100859 alone (*Bottom*; uncorrected). Blue, genes differentially expressed with the combined reference. With GSE100859 alone, 87–89% of these genes keep their direction ($r = 0.64–0.66$), and every key pathway of the shared signature is recovered. (*B*) Genes differentially expressed (adjusted $P < 0.05$, fold change $\geq 2$) between groups of the same sample type from different data sources (*Bottom*) and in the tumor–fetal comparisons (*Top*), before and after batch correction. Before correction, data source alone produces 448–3,853 differentially expressed genes, as many as the biological comparisons; same-type comparisons are 0 after correction by construction.

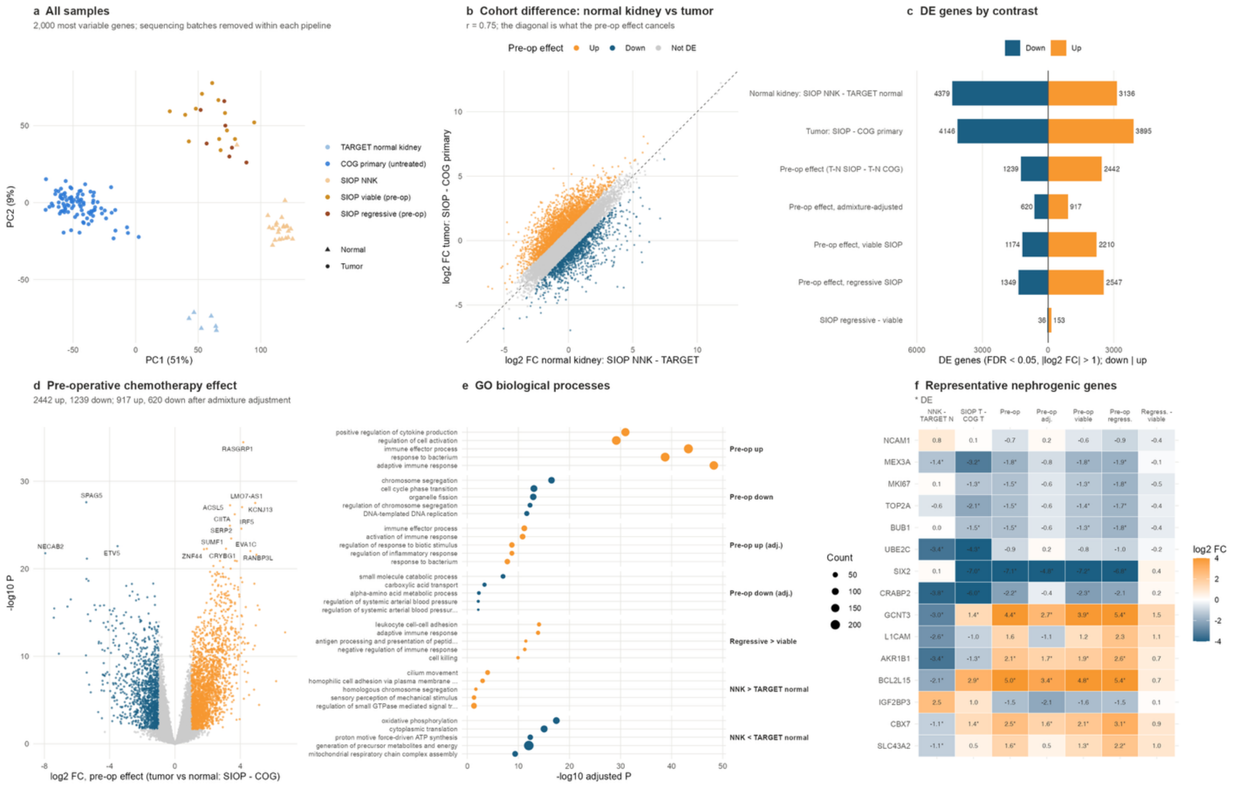


**Supplementary Figure S3. Children’s Oncology Group and International Society of Paediatric Oncology tumors, each referenced to its own normal kidney.** COG, TARGET and MP2PRT primary tumors (untreated) and 6 TARGET normal kidneys; SIOP, GSE303967 favorable-histology tumors after vincristine and actinomycin D, and non-neoplastic kidney (NNK). (a) Principal components of all samples. (b) $\log_2$ fold change between the cohorts’ normal kidneys against that between their tumors; colored, genes changed by pre-operative chemotherapy. (c) Genes called in each contrast (FDR < 0.05, $|\log_2$ fold change$| > 1$). (d) Volcano plot depicting the effect of pre-operative chemotherapy. (e) Top GO biological processes of each gene list. (f) Representative nephrogenic genes in each contrast; *, called.

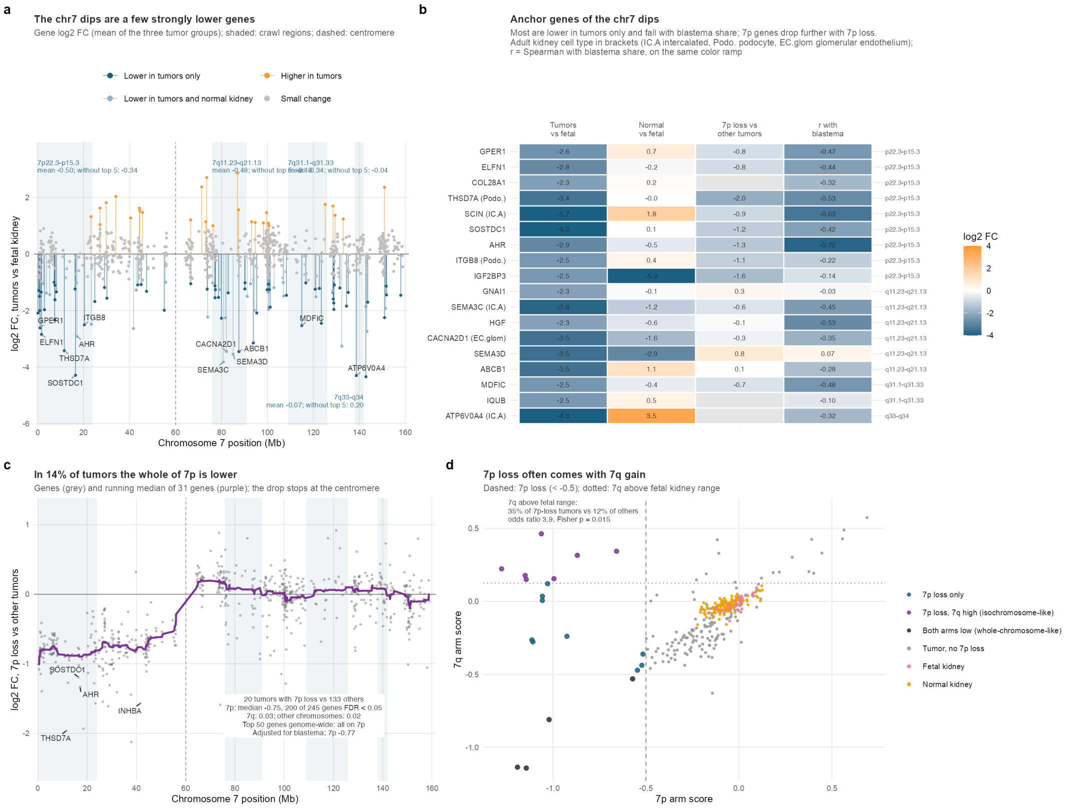


| | Tumors vs fetal | Normal vs fetal | 7p loss vs other tumors | r with blastema | |
|---|---|---|---|---|---|
| GPER1 | -2.6 | 0.7 | -0.8 | -0.47 | p22.3-p15.3 |
| ELFN1 | -2.8 | -0.2 | -0.8 | -0.44 | p22.3-p15.3 |
| COL28A1 | -2.3 | 0.2 | | -0.32 | p22.3-p15.3 |
| THSD7A (Podo.) | -3.4 | -0.0 | -2.0 | -0.53 | p22.3-p15.3 |
| SCIN (IC.A) | -5.7 | 1.8 | -0.9 | -0.63 | p22.3-p15.3 |
| SOSTDC1 | -4.3 | 0.1 | -1.2 | -0.42 | p22.3-p15.3 |
| AHR | -2.9 | -0.5 | -1.3 | -0.72 | p22.3-p15.3 |
| ITGB8 (Podo.) | -2.5 | 0.4 | -1.1 | -0.22 | p22.3-p15.3 |
| IGF2BP3 | -2.5 | -5.2 | -1.6 | -0.14 | p22.3-p15.3 |
| GNAI1 | -2.3 | -0.1 | 0.3 | -0.03 | q11.23-q21.13 |
| SEMA3C (IC.A) | -3.8 | -1.2 | -0.6 | -0.45 | q11.23-q21.13 |
| HGF | -2.3 | -0.6 | -0.1 | -0.53 | q11.23-q21.13 |
| CACNA2D1 (EC.glom) | -3.5 | -1.6 | -0.3 | -0.35 | q11.23-q21.13 |
| SEMA3D | -3.5 | -2.9 | 0.8 | 0.07 | q11.23-q21.13 |
| ABCB1 | -3.5 | 1.1 | 0.1 | -0.28 | q11.23-q21.13 |
| MDFIC | -2.5 | -0.4 | -0.7 | -0.48 | q31.1-q31.33 |
| IQUB | -2.5 | 0.5 | | -0.10 | q31.1-q31.33 |
| ATP6V0A4 (IC.A) | -4.3 | 3.5 | | -0.32 | q33-q34 |



**Supplementary Figure S4.** Chromosome 7: tissue-level deficits and an arm-level 7p loss. (a) Gene log2 fold change against fetal kidney along chromosome 7 (mean of the three tumor groups), colored by class; shaded, the crawl regions lower in tumors; dashed, the centromere. Each region's mean log2 fold change is given with and without its five most negative genes. (b) Anchor genes of the dips: log2 fold change in tumors and in normal kidney against fetal kidney, in tumors with 7p loss against the other tumors, and Spearman r with the blastema share; adult kidney cell type in brackets. (c) Gene log2 fold change in the 20 tumors with 7p loss (7p arm score below −0.5) against the 133 other tumors along chromosome 7, with a running median of 31 genes: the whole of 7p is lower (median −0.75), with a step at the centromere and no change on 7q. (d) 7p against 7q arm score for every sample, colored by pattern; 7q lies above the fetal kidney range in 35% of tumors with 7p loss against 12% of the others (odds ratio 3.9, Fisher $P = 0.015$).

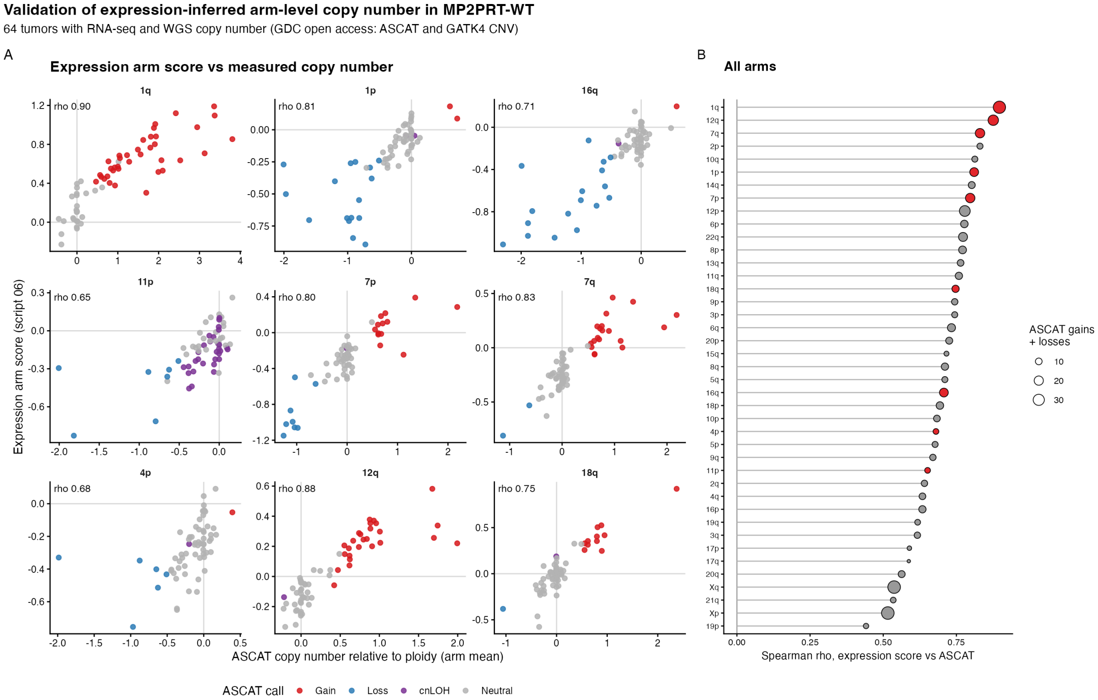


**Supplementary Figure S5.** Expression arm scores against measured copy number in MP2PRT. Sixty-four tumors (51 patients) with RNA-seq and whole-genome sequencing (WGS) copy number (Genomic Data Commons, open access). (*A*) Arm score (mean expression across the arm relative to fetal kidney, each tumor centered on its genome-wide median) against ASCAT copy number of the arm relative to tumor ploidy, for nine arms that change in WT. Points are colored by the ASCAT call: gain or loss over more than half of the arm, or copy-neutral loss of heterozygosity (cnLOH) over more than half of the arm. $\rho$, Spearman correlation. (*B*) Spearman correlation of arm score and ASCAT copy number for every arm; point size, number of ASCAT gains plus losses; red, the arms in *A*. The median correlation across 41 arms is 0.71; ASCAT and GATK4 copy number agree with each other at a median of 0.66.

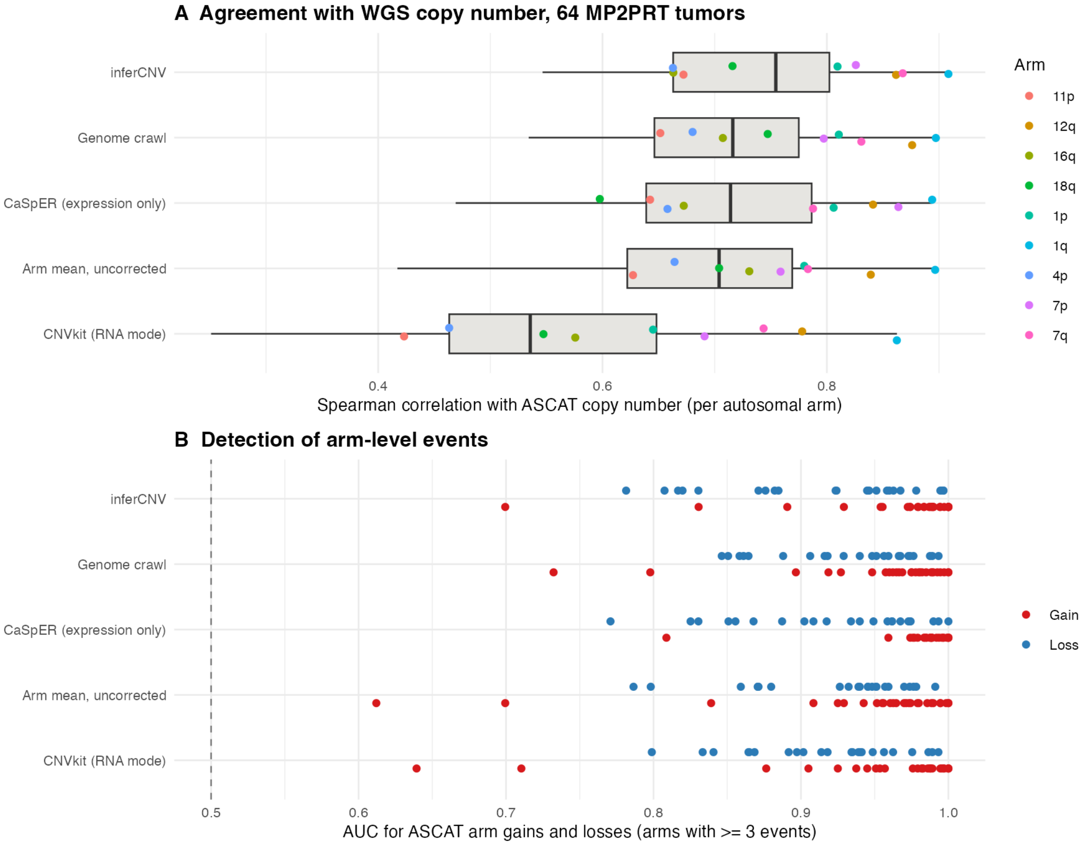


**Supplementary Figure S6.** Comparison with other methods for reading copy number from bulk RNA-seq. Sixty-four MP2PRT tumors; every method uses the same counts and the 33-sample fetal kidney reference: Genome Crawler arm scores, the same arm mean without batch correction, inferCNV (tumor samples as cells, fetal kidney as the reference group, no hidden Markov model), the expression signal of CaSpER, and CNVkit in RNA mode. (*A*) Spearman correlation of each method’s per-sample arm value with ASCAT copy number, for every autosomal arm (box) and for the arms that change in Wilms tumor (colored points). (*B*) Area under the receiver operating characteristic curve (AUC) of each method’s arm value for ASCAT gains (red) and losses (blue), for arms with at least 3 events. Median $\rho$: inferCNV 0.75, Genome Crawler 0.72, CaSpER 0.71, uncorrected arm mean 0.70, CNVkit 0.54.

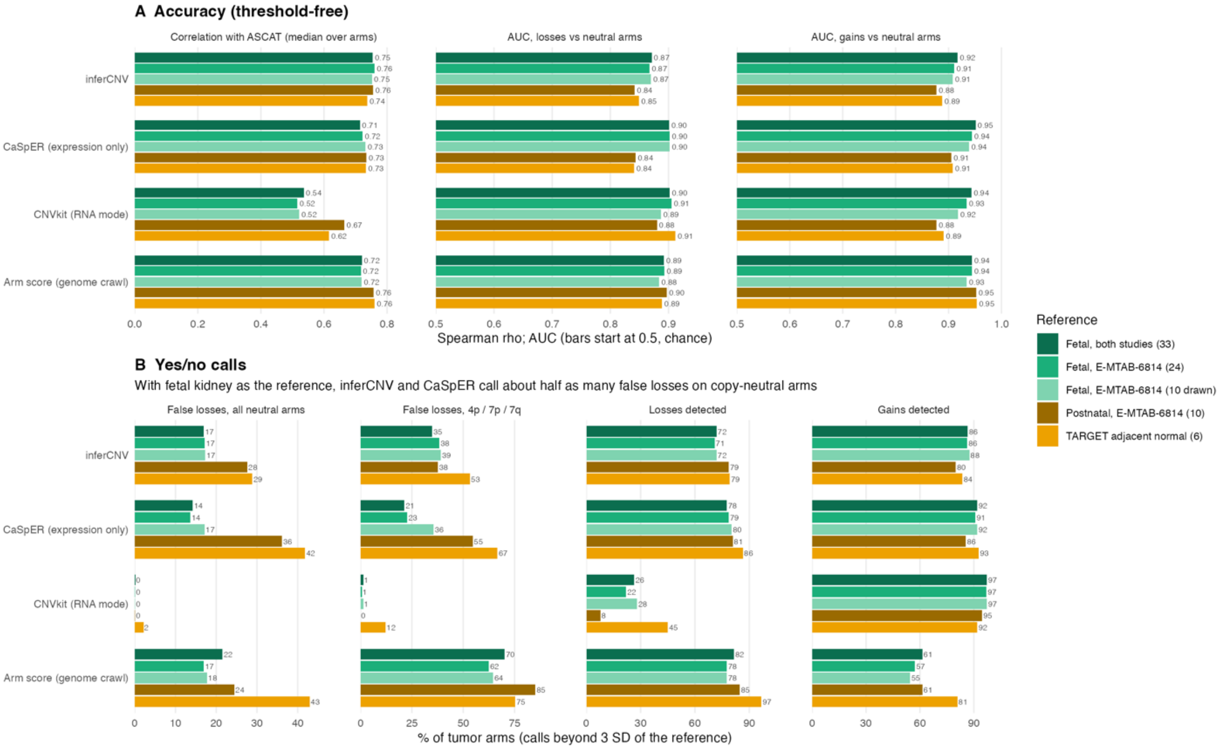


**Supplementary Figure S7.** Fetal versus mature reference for reading copy number from expression. Sixty-four MP2PRT tumors; each method was run with five references and scored against ASCAT on autosomal arms: fetal kidney from E-MTAB-6814 (24 samples, and 10 drawn at random to match the postnatal reference), postnatal kidney from the same study (newborn to 8 years, $n = 10$), fetal kidney from both studies ($n = 33$), and TARGET kidney adjacent to the tumor ($n = 6$). (*A*) Threshold-free accuracy: median per-arm Spearman correlation, and AUC of the arm value for ASCAT losses and gains against copy-neutral arms, pooled over arms and tumors. (*B*) Calls beyond 3 SD of the reference: false losses among copy-neutral arms (all arms, and 4p, 7p and 7q), and the share of ASCAT gains and losses detected. Bars are grouped by method and labeled with their values; AUC bars start at 0.5 (chance), the others at 0. Greens, fetal references; brown, postnatal kidney from the same study; orange, TARGET adjacent normal kidney. With fetal kidney, inferCNV and CaSpER call about half as many false losses (14–17% vs. 28–42% of copy-neutral arms); the per-arm correlation and the arm score’s AUC do not depend on the reference.

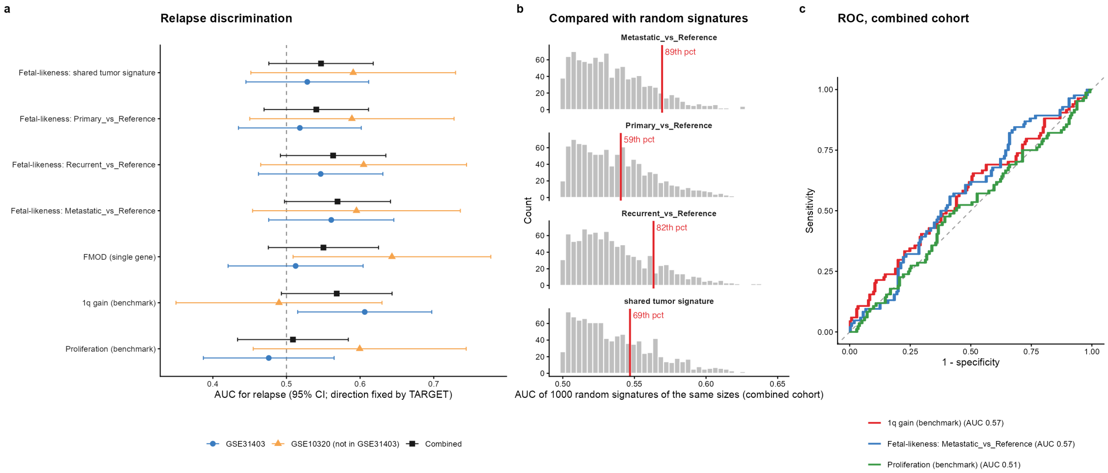



**Supplementary Figure S8.** Validation of the fetal-reference scores against relapse. 271 favorable-histology tumors (84 relapses) from GSE31403 and GSE10320; every score was specified in TARGET before testing. (a) AUC for relapse with 95% confidence intervals, in each series and combined, for the four fetal-likeness scores, the top single gene (FMOD) and the 1q and proliferation benchmarks. (b) AUC of each fetal-likeness score against 1,000 random signatures of the same size (combined cohort); red line, the score's percentile. (c) Receiver operating characteristic curves of the best fetal-likeness score, 1q gain and proliferation.

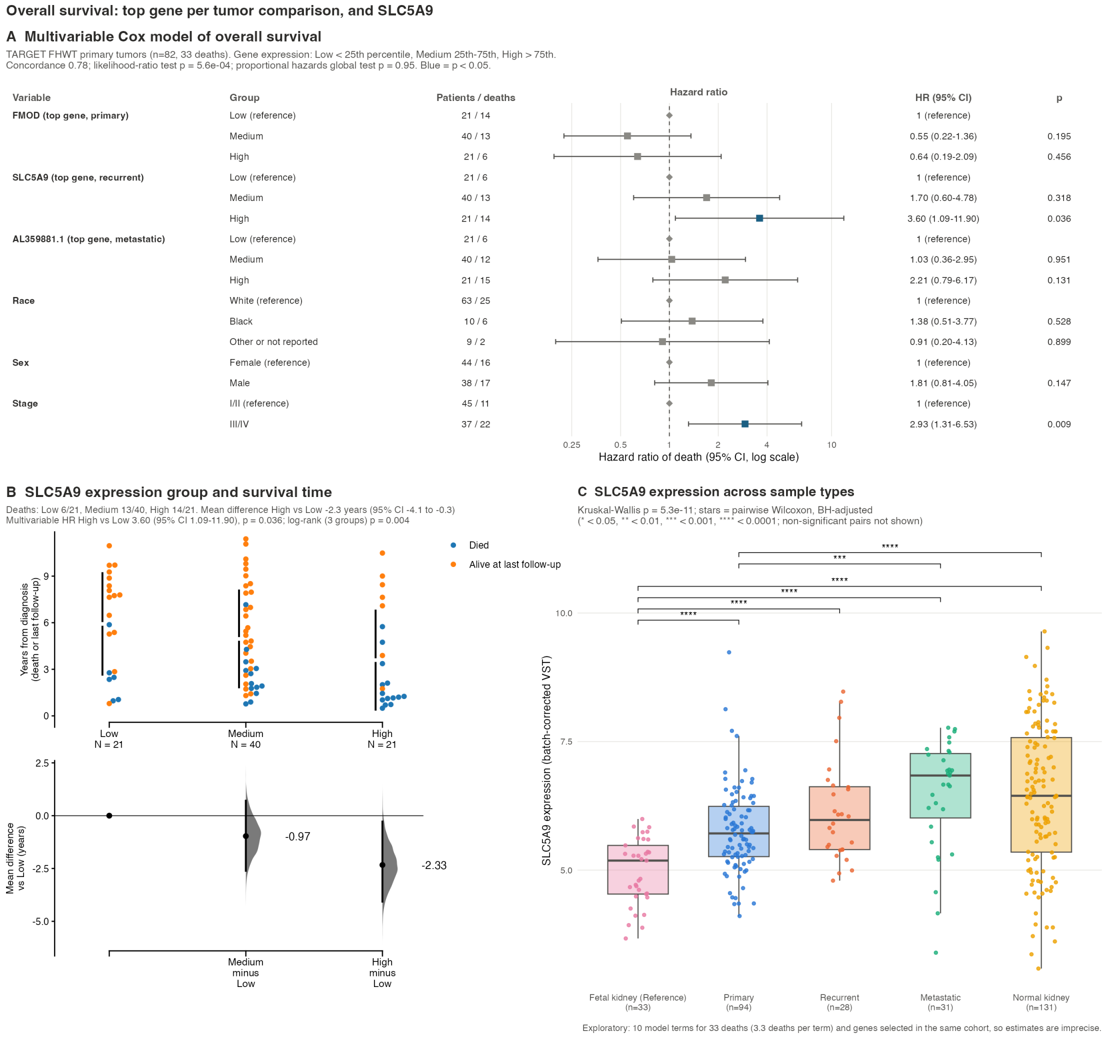


**Supplementary Figure S9.** *SLC5A9* and overall survival in TARGET favorable-histology primary tumors ($n$ = 82, 33 deaths). (*A*) Multivariable Cox model of overall survival with the top survival gene of each tumor comparison (*FMOD*, primary; *SLC5A9*, recurrent; *AL359881.1, metastatic*), each grouped by expression as low (below the 25th percentile, reference), medium or high (above the 75th percentile), together with race, sex and stage (I/II vs. III/IV). Hazard ratios with 95% confidence intervals are adjusted for every other variable. High *SLC5A9* (HR 3.60, 95% CI 1.09–11.90, P = 0.036) and stage III/IV (HR 2.93, 1.31–6.53, P = 0.009) are associated with worse survival. The model has 10 terms for 33 deaths and its genes were selected in the same cohort, so the estimates are exploratory. (*B*) Observed time from diagnosis to death or last follow-up by *SLC5A9* group (low $n$ = 21, medium $n$ = 40, high $n$ = 21), with the mean difference from the low group and its 95% bootstrap confidence interval; log-rank $P$ = 0.004 across the three groups. Observed times mix deaths and censored follow-up, so the mean differences are descriptive. (*C*) *SLC5A9* expression in fetal kidney ($n$ = 33), primary ($n$ = 94), recurrent ($n$ = 28) and metastatic ($n$ = 31) tumors and normal kidney (n = 131); Kruskal–Wallis $P = 5.3 \times 10^{-11}$.

### Supplementary Tables

**Supplementary Table S1.** RNA-seq samples analyzed, by data source and sample type

| Source | Processing | Primary | Recurrent | Metastatic | Normal kidney | Fetal kidney |
| --- | --- | --- | --- | --- | --- | --- |
| TARGET-WT | GDC | 82 | 5 | 1 | 6[a] | – |

| Source | Processing | Primary | Recurrent | Metastatic | Normal kidney | Fetal kidney |
| --- | --- | --- | --- | --- | --- | --- |
| MP2PRT-WT | GDC | 12 | 23 | 30 | – | – |
| GTEx v10 kidney | GTEx portal | – | – | – | 115[b] | – |
| E-MTAB-6814 | GDC workflow, reprocessed | – | – | – | 10[c] | 24 |
| GSE100859 | GDC workflow, reprocessed | – | – | – | – | 9 |
| GSE303967 (SIOP)[d] | GDC workflow, reprocessed | 20 | – | – | 23 | – |
| Total | | 114 | 28 | 31 | 154 | 33 |

FHWT only; 42 anaplastic TARGET primary tumors were excluded. GDC: STAR two-pass alignment to GRCh38.d1.vd1 with GENCODE v36; the fetal series were reprocessed from raw reads with the same workflow (STAR 2.7.5c). [a]Normal kidney adjacent to the tumor. [b]Adult kidney, 104 cortex and 11 medulla. [c]Postnatal kidney, 0 days to 8 years.

**Supplementary Table S2.** GO biological processes of the gene categories of Figure 3b. TARGET favorable-histology primary tumors against the 6 adjacent normal kidneys and against 6 of the 33 fetal kidneys, 1000 random draws of 6 tumors; genes are classed by their consensus call (differentially expressed in at least 95% of draws) against each reference.

| Category (genes) | GO biological process | GO ID | Genes | Fold enrichment | Adjusted *P* | Example genes |
| --- | --- | --- | --- | --- | --- | --- |
| Up vs both (114) | ephrin receptor signaling pathway | GO:0048013 | 5/88 | 16.8 | $1.8 \times 10^{-2}$ | *CDK5R1*, *CHN1*, *ANKS1B*, *FYN*, *NGEF* |
| | L-serine metabolic process | GO:0006563 | 3/88 | 38.4 | $4.4 \times 10^{-2}$ | *PSAT1*, *SHMT2*, *SDS* |
| Down vs both (257) | angiogenesis | GO:0001525 | 24/226 | 3.0 | $2.1 \times 10^{-3}$ | *CEACAM1*, *GATA2*, *TEK*, *EDN1*, *SEMA4A* |
| | tissue morphogenesis | GO:0048729 | 23/226 | 2.8 | $1.0 \times 10^{-2}$ | *HNF1B*, *GCNT3*, *NTN4*, *CEACAM1*, *EDN1* |
| | wound healing | GO:0042060 | 18/226 | 3.1 | $1.5 \times 10^{-2}$ | *SERPINA1*, *CEACAM1*, *GATA2*, *EDN1*, *ITGA2* |
| | negative regulation of blood coagulation | GO:0030195 | 6/226 | 9.7 | $1.5 \times 10^{-2}$ | *CEACAM1*, *EDN1*, *NOS3*, *TFPI*, *THBS1* |
| | positive regulation of G protein-coupled receptor signaling pathway | GO:0045745 | 4/226 | 14.6 | $3.5 \times 10^{-2}$ | *EDN1*, *ITGB3*, *GPER1*, *PDE6G* |
| Up vs normal only (1,170) | chromosome segregation | GO:0007059 | 113/998 | 3.9 | $1.7 \times 10^{-35}$ | *CENPF*, *TOP2A*, *MKI67*, *NUF2*, *TPX2* |
| | DNA-templated DNA replication | GO:0006261 | 64/998 | 5.3 | $2.9 \times 10^{-28}$ | *TICRR*, *ORC1*, *CDC45*, *CDT1*, *CDC6* |
| | cell cycle phase transition | GO:0044770 | 106/998 | 2.8 | $1.6 \times 10^{-20}$ | *CENPF*, *TICRR*, *NUF2*, *UBE2C*, *AURKB* |
| | regulation of chromosome segregation | GO:0051983 | 47/998 | 5.1 | $1.2 \times 10^{-19}$ | *CENPF*, *MKI67*, *NUF2*, *UBE2C*, *AURKB* |

| Category (genes) | GO biological process | GO ID | Genes | Fold enrichment | Adjusted *P* | Example genes |
|---|---|---|---|---|---|---|
| | positive regulation of cell cycle process | GO:0090068 | 63/998 | 3.9 | $1.2 \times 10^{-19}$ | *UBE2C*, *AURKB*, *NCAPG*, *BUB1*, *BIRC5* |
| Down vs normal only (1,307) | monocarboxylic acid metabolic process | GO:0032787 | 95/1117 | 2.3 | $2.4 \times 10^{-11}$ | *FBP1*, *OGDHL*, *ADH1B*, *ACSL1*, *FMO2* |
| | renal system process | GO:0003014 | 31/1117 | 4.0 | $1.1 \times 10^{-8}$ | *ATP6V0A4*, *CLCNKB*, *AQP6*, *AQP3*, *SPX* |
| | positive regulation of inflammatory response | GO:0050729 | 30/1117 | 3.6 | $1.9 \times 10^{-7}$ | *PTGER3*, *CX3CL1*, *LPL*, *NEAT1*, *NFKBIZ* |
| | lipid catabolic process | GO:0016042 | 53/1117 | 2.5 | $1.9 \times 10^{-7}$ | *LIPH*, *SPP1*, *PLA1A*, *LPL*, *PLAAT4* |
| | response to bacterium | GO:0009617 | 77/1117 | 2.1 | $2.4 \times 10^{-7}$ | *AQP1*, *CDH1*, *NR4A1*, *SLC15A2*, *F2RL1* |
| Up vs fetal only (121) | C4-dicarboxylate transport | GO:0015740 | 4/72 | 32.8 | $9.9 \times 10^{-3}$ | *SLC13A3*, *ABAT*, *SLC1A5*, *SLC25A10* |
| | organic anion transport | GO:0015711 | 9/72 | 5.4 | $1.6 \times 10^{-2}$ | *SLC16A9*, *SLC13A3*, *ABAT*, *ACE*, *SLC2A4* |
| | response to lipopolysaccharide | GO:0032496 | 8/72 | 6.1 | $1.6 \times 10^{-2}$ | *MMP9*, *ACE*, *S100A9*, *C2*, *ACP5* |
| | steroid catabolic process | GO:0006706 | 3/72 | 34.5 | $2.0 \times 10^{-2}$ | *HSD17B11*, *HSD17B14*, *CYP27B1* |
| | negative regulation of tumor necrosis factor production | GO:0032720 | 4/72 | 16.4 | $2.1 \times 10^{-2}$ | *ARRB2*, *LILRB4*, *ACP5*, *HAVCR2* |
| Down vs fetal only (96) | heart development | GO:0007507 | 15/83 | 4.7 | $4.6 \times 10^{-4}$ | *SEMA3C*, *PDGFRA*, *SNAI1*, *APLNR*, *CPE* |
| | muscle cell differentiation | GO:0042692 | 12/83 | 5.8 | $4.6 \times 10^{-4}$ | *PDGFRA*, *PGM5*, *APLNR*, *ADAMTS15*, *GATA6* |
| | digestive tract development | GO:0048565 | 7/83 | 12.3 | $4.6 \times 10^{-4}$ | *PDGFRA*, *GATA6*, *PTK6*, *CLDN18*, *CLMP* |
| | epidermis development | GO:0008544 | 10/83 | 6.8 | $4.6 \times 10^{-4}$ | *COL7A1*, *APCDD1*, *LDB2*, *SNAI1*, *GATA6* |
| | cardiac chamber morphogenesis | GO:0003206 | 7/83 | 11.6 | $4.6 \times 10^{-4}$ | *SEMA3C*, *APLNR*, *CPE*, *GATA6*, *TPM1* |

Over-representation of GO biological processes (clusterProfiler enrichGO; universe, all tested genes; Benjamini–Hochberg adjusted $P < 0.05$). Up to five terms per category, skipping terms that share at least half of their genes (Jaccard index $\geq 0.5$) with a higher-ranked term; Up vs both had two significant terms. Genes, category genes in the term / category genes with a GO annotation. Example genes, the term’s genes with the largest median $\log_2$ fold change against normal kidney. The 3 genes with opposite calls were not tested.

**Supplementary Table S3.** Strongest TARGET survival genes of the primary- and recurrent-tumor gene sets, tested for relapse in the Children’s Oncology Group arrays. For each gene set (genes differentially expressed between fetal kidney and primary or recurrent tumors), the 10 genes with the smallest per-gene overall-survival $P$ in TARGET FHWT primary tumors ($n = 82$, 33 deaths) that are on HG-U133A were taken, each oriented by the sign of its TARGET hazard ratio (HR), before testing in 271 tumors from

GSE31403 and GSE10320 (84 relapses). Seven genes are in both lists. *Top:* each gene; AUC for relapse with DeLong 95% CI and Benjamini–Hochberg FDR across the 20 tests. *Bottom:* the mean of the 10 oriented, within-series z-scores (top-10 score): AUC, odds ratio (OR) per SD from logistic regression adjusted for series and stage (I/II vs. III–V), additionally adjusted for a 1q expression score, and the percentile of the AUC among 1,000 random sets of 10 genes from the same signature, each oriented by its own TARGET HR. Scores of 5 or 20 genes give AUC 0.58, and scores of 50 or 100 genes 0.55–0.56.

| Gene | Gene set | Direction in TARGET | TARGET HR per SD | TARGET $P$ | COG AUC for relapse (95% CI) | COG FDR |
| --- | --- | --- | --- | --- | --- | --- |
| *SHROOM2* | recurrent | protective | 0.57 | 0.0001 | 0.55 (0.48–0.63) | 0.16 |
| *FMOD* | primary and recurrent | protective | 0.54 | 0.0003 | 0.55 (0.48–0.63) | 0.16 |
| *DNMBP* | recurrent | protective | 0.55 | 0.0004 | 0.49 (0.42–0.57) | 0.58 |
| *BICC1* | primary and recurrent | protective | 0.55 | 0.0004 | 0.55 (0.48–0.62) | 0.16 |
| *DPM3* | primary and recurrent | adverse | 1.71 | 0.0005 | 0.56 (0.49–0.63) | 0.16 |
| *FZD1* | primary and recurrent | protective | 0.52 | 0.0005 | 0.55 (0.48–0.62) | 0.16 |
| *GNLY* | primary and recurrent | adverse | 1.58 | 0.0006 | 0.54 (0.47–0.62) | 0.16 |
| *TMPRSS3* | primary and recurrent | protective | 0.49 | 0.0007 | 0.53 (0.46–0.61) | 0.23 |
| *COL4A5* | primary and recurrent | protective | 0.54 | 0.001 | 0.55 (0.48–0.62) | 0.16 |
| *NKG7* | recurrent | adverse | 1.77 | 0.001 | 0.50 (0.42–0.57) | 0.58 |
| *COL4A6* | primary | protective | 0.66 | 0.0013 | 0.53 (0.46–0.61) | 0.23 |
| *CDH3* | primary | protective | 0.56 | 0.0018 | 0.56 (0.48–0.63) | 0.16 |
| *UXS1* | primary | protective | 0.54 | 0.0018 | 0.55 (0.47–0.62) | 0.16 |

| Top-10 score | AUC (95% CI) | OR per SD, adjusted for series and stage | Also adjusted for 1q | Percentile among random signature-gene sets |
| --- | --- | --- | --- | --- |
| Primary gene set | 0.59 (0.52–0.66) | 1.48 ($P = 0.0052$) | 1.42 ($P = 0.015$) | 98th |
| Recurrent gene set | 0.59 (0.51–0.66) | 1.41 ($P = 0.012$) | 1.35 ($P = 0.032$) | 97th |

**Supplementary Table S4.** Developing kidney RNA-seq

| Series | Kidney samples | Age | Library | Uniquely mapped reads | Use |
| --- | --- | --- | --- | --- | --- |
| E-MTAB-6814 (Cardoso-Moreira et al.) | 39: 29 prenatal, 10 postnatal | 5–20 wpc; 0 days to 8 years | PolyA, reverse-stranded, single-end 101 bp | 83–94% (median 92%) | Fetal reference (24 prenatal); normal kidney and source bridge (10 postnatal); time course (30, 5 wpc to 7 months) |
| GSE100859 (Lindström et al.) | 9 prenatal | 9.5–21 wpc | PolyA, reverse-stranded, paired-end 2 × 76 bp | 86–91% (median 89%) | Fetal reference; second fetal series in Figure 1d |

Raw reads from the European Nucleotide Archive (PRJEB26969, SRP111183). Key: *wpc*, weeks post conception. Not used: ERR2598172 (pooled kidney and testis) and five prenatal outliers; one 6-month infant and the three samples from children aged 2–8 years were left out of the time course only.

**Supplementary Table S5.** Additional data sets

| Data | Source | Samples | Processing | Used for |
| --- | --- | --- | --- | --- |
| CN, WGS | MP2PRT-WT, GDC (open access) | 64 tumors (51 patients) | ASCAT and GATK4 segments; arm level, hg38 | Validation of arm scores (Supplementary Figures S5–S7) |
| CN, methylation arrays | TARGET-WT Illumina 450K, GDC; 40 TCGA-KIRC normal kidney arrays | 88 tumors | conumee; arm level, hg19 | Validation of arm scores in TARGET |
| GEA with relapse | GSE31403, Affymetrix HG-U133A | 203 of 224 tumors; 55 relapses | RMA, as deposited | Relapse validation (Supplementary Figure S8) |
| GEA with relapse | GSE10320, Affymetrix HG-U133A | 68 of 144 tumors; 29 relapses | PDNN, as deposited; local stage III | Relapse validation (Supplementary Figure S8) |
| Clinical data | TARGET-WT clinical files; GDC case records (MP2PRT-WT) | 82 TARGET primary tumors; 33 deaths | Overall survival, stage | Survival analysis (Figure 2d and e) |
| snRNA-seq, WT | ScPCA SCPCP000006 | 39 libraries (21FHWT) | Compartment pseudobulk (CPM) | Cell of origin of genes (Supplementary Figure S4) |
| snRNA-seq, adult kidney | GSE121862 | – | Published cell-type markers | Cell types of chr 7 genes (Supplementary Figure S4) |
| Drug–gene interactions | DGIdb 5 (queried 4 November 2026) | – | Approved, inhibitory, curated interactions | Druggable targets (Figure 6a) |

The two-array series overlap by 76 tumors; each tumor was counted once (combined cohort, 271 tumors and 84 relapses). Key: CN, Copy Number; WGS, Whole genome sequencing; GEA, Gene Expression Arrays; WT, Wilms tumor

**Supplementary Table S6.** Sensitivity of Genome Crawler to its settings. Each setting was changed alone and compared with the main run (10-Mb window, degree 2, uniform weights, 1-Mb grid). Values are ranges across the four comparisons with fetal kidney (primary, recurrent and metastatic tumors and normal kidney). Overlap, Jaccard index in base pairs of the significant regions in each direction. 1q covered, fraction of 1q in regions higher in the group than in fetal kidney.

| Setting | SG curve correlation with main run | Region overlap, higher in group | Region overlap, higher in fetal kidney | 1q covered, tumors | 1q covered, normal kidney |
|---|---|---|---|---|---|
| Main run | 1 | 1 | 1 | 86–95% | 18% |
| 5-Mb window | 0.72–0.83 | 0.38–0.58 | 0.44–0.59 | 73–79% | 14% |
| 20-Mb window | 0.82–0.92 | 0.30–0.60 | 0.31–0.60 | 98–100% | 0% |
| Degree 0 (moving mean) | 0.79–0.90 | 0.31–0.63 | 0.43–0.61 | 86–95% | 0% |
| Degree 3 | 0.92–0.95 | 0.69–0.87 | 0.79–0.90 | 86–95% | 18% |
| Tricube kernel | 0.93–0.96 | 0.69–0.83 | 0.72–0.89 | 91–95% | 18% |
| Gene-centered windows | 0.98–0.99 | 0.73–0.84 | 0.77–0.86 | 87% | 19% |

**Supplementary Table S7.** Genome Crawler parameters.

| Parameter | Value | Meaning |
|---|---|---|
| Reference | Fetal kidney ($n = 33$) | Baseline for every comparison |
| Groups | Primary, recurrent and metastatic tumors; normal kidney | Compared with the reference |
| Minimum expression | Mean VST $\geq 6$ in either group | Genes below this in both groups are dropped |
| Standard error floor | 5th percentile | Lower bound on the gene-level standard error |
| Window / step | 10 Mb / 1 Mb | Width and step of the moving window |
| Window centers | Regular grid | Alternative: one window centered on every gene |
| Polynomial degree | 2 | Reduced to 0 where the center has fewer than 2 genes on one side |
| Kernel | Uniform | Alternative: tricube |
| Gene weights | $1/\mathrm{SE}^2$ | Precision weights |
| Minimum genes per window | 10 | Windows with fewer genes are skipped |
| Chromosomes | 1–22, X | |
| Window call | fry FDR $< 0.05$, $\lvert \mathrm{SG}\ \log_2 \mathrm{FC} \rvert \geq 0.25$, same direction | Significant window |
| Arm call | fry FDR $< 0.05$, $\lvert \mathrm{weighted}\ \log_2 \mathrm{FC} \rvert \geq 0.125$ | Significant arm |
| Per-sample call | Fetal kidney mean ± 3 SD | Arm score above or below the fetal range |
| 7p loss | 7p arm score $< -0.5$ (strict, $< -0.8$) | Tumors with 7p loss |
| Per-sample profiles | 10-Mb window every 2 Mb, degree 0, values capped at ±2 | Genome views of single samples |

### Supplementary Data

**Supplementary Data S1.** Fetal-reference signature genes (fetal_reference_signature_genes.csv). Genes differentially expressed (limma-voom; adjusted $P < 0.05$, |log2 fold change| $> 1$) in the same direction against all three tumor groups: 985 higher in fetal kidney and 679 higher in tumors. log2 fold change is tumor / fetal kidney (n = 33) for primary, recurrent and metastatic tumors, with its FDR; for primary tumors, values are medians over 100 draws of 33 samples, and consensus_Primary is the fraction of draws in which the gene was called.

**Supplementary Data S2.** Primary tumors against adjacent normal kidney and against fetal kidney at equal sample size (primary_vs_normal_and_fetal_reference_DE.csv). In each of 1,000 draws, 6 TARGET favorable-histology primary tumors were compared (limma-voom) with the 6 TARGET adjacent normal kidneys and with 6 of the 33 fetal kidneys. Genes differentially expressed (adjusted $P < 0.05$, |log2 fold change| > 1) in the same direction in at least 95% of draws are consensus DEGs: 2,851 against normal kidney and 591 against fetal kidney. log2 fold change (primary / reference) and FDR are medians over the draws; category combines the two calls, as in Figure 3.

### Supplementary References


1. Cardoso-Moreira M, Halbert J, Valloton D, et al. Gene expression across mammalian organ development. *Nature*. 2019;571(7766):505-509. doi:10.1038/s41586-019-1338-5

2. Lindström NO, McMahon JA, Guo J, et al. Conserved and divergent features of human and mouse kidney organogenesis. *Journal of the American Society of Nephrology*. 2018;29(3). doi:10.1681/ASN.2017080887

3. Heath AP, Ferretti V, Agrawal S, et al. The NCI Genomic Data Commons. *Nat Genet*. 2021;53(3). doi:10.1038/s41588-021-00791-5

4. Zhong Y, Wan YW, Pang K, Chow LML, Liu Z. Digital sorting of complex tissues for cell type-specific gene expression profiles. *BMC Bioinformatics*. 2013;14:89. doi:10.1186/1471-2105-14-89

5. Patel AP, Tirosh I, Trombetta JJ, et al. Single-cell RNA-seq highlights intratumoral heterogeneity in primary glioblastoma. *Science*. 2014;344(6190):1396-1401. doi:10.1126/science.1254257

6. Serin Harmanci A, Harmanci AO, Zhou X. CaSpER identifies and visualizes CNV events by integrative analysis of single-cell or bulk RNA-sequencing data. *Nat Commun*. 2020;11(1):89. doi:10.1038/s41467-019-13779-x

7. Talevich E, Shain AH, Botton T, Bastian BC. CNVkit: Genome-Wide Copy Number Detection and Visualization from Targeted DNA Sequencing. *PLoS Comput Biol*. 2016;12(4). doi:10.1371/journal.pcbi.1004873

8. Gadd S, Huff V, Huang CC, et al. Clinically relevant subsets identified by gene expression patterns support a revised ontogenic model of Wilms tumor: A Children’s Oncology Group study. *Neoplasia (United States)*. 2012;14(8). doi:10.1593/neo.12714

9. Huang CC, Gadd S, Breslow N, et al. Predicting relapse in favorable histology wilms tumor using gene expression analysis: A report from the renal tumor committee of the children’s oncology group. *Clinical Cancer Research*. 2009;15(5). doi:10.1158/1078-0432.CCR-08-1030

10. Chagtai T, Zill C, Dainese L, et al. Gain of 1q as a prognostic biomarker in Wilms Tumors (WTs) treated with preoperative chemotherapy in the International Society of Paediatric Oncology (SIOP) WT 2001 trial: A SIOP renal tumours biology consortium study. *Journal of Clinical Oncology*. 2016;34(26):3195-3203. doi:10.1200/JCO.2015.66.0001

11. Gratias EJ, Dome JS, Jennings LJ, et al. Association of chromosome 1q gain with inferior survival in favorable-histology Wilms tumor: A report from the Children’s Oncology Group. *Journal of Clinical Oncology*. 2016;34(26):3189-3194. doi:10.1200/JCO.2015.66.1140

12. Slomp A, Moesbergen LM, Gong JN, et al. Multiple myeloma with 1q21 amplification is highly sensitive to MCL-1 targeting. *Blood Adv*. 2019;3(24). doi:10.1182/bloodadvances.2019000702

13. Treger TD, Chowdhury T, Pritchard-Jones K, Behjati S. The genetic changes of Wilms tumour. *Nat Rev Nephrol*. 2019;15(4):240-251. doi:10.1038/s41581-019-0112-0

14. Cannon M, Stevenson J, Stahl K, et al. DGIdb 5.0: rebuilding the drug-gene interaction database for precision medicine and drug discovery platforms. *Nucleic Acids Res*. 2024;52(D1). doi:10.1093/nar/gkad1040

15. Natrajan R, Little SE, Reis-Filho JS, et al. Amplification and overexpression of CACNA1E correlates with relapse in favorable histology Wilms’ tumors. *Clin Cancer Res*. 2006;12(24):7284-7293. doi:10.1158/1078-0432.CCR-06-1567

16. Gadd S, Huff V, Walz AL, et al. A Children’s Oncology Group and TARGET initiative exploring the genetic landscape of Wilms tumor. *Nat Genet*. 2017;49(10):1487-1494. doi:10.1038/ng.3940

17. Barra J, Taverna F, Bong F, Ahmed I, Karakach TK. Error modelled gene expression analysis (EMOGEA) provides a superior overview of time course RNA-seq measurements and low count gene expression. *Brief Bioinform*. 2024;25(3). doi:10.1093/bib/bbae233

18. Savitzky A, Golay MJE. Smoothing and differentiation of data by simplified least squares procedures. *Anal Chem*. 1964;36(8):1627-1639. doi:10.1021/ac60214a047

19. Ritchie ME, Phipson B, Wu D, et al. limma powers differential expression analyses for RNA-sequencing and microarray studies. *Nucleic Acids Res*. 2015;43(7):e47. doi:10.1093/nar/gkv007

20. Law CW, Chen Y, Shi W, Smyth GK. voom: precision weights unlock linear model analysis tools for RNA-seq read counts. *Genome Biol*. 2014;15(2):R29. doi:10.1186/gb-2014-15-2-r29

21. Wu D, Lim E, Vaillant F, Asselin-Labat ML, Visvader JE, Smyth GK. ROAST: rotation gene set tests for complex microarray experiments. *Bioinformatics*. 2010;26(17):2176-2182. doi:10.1093/bioinformatics/btq401

22. Giner G, Smyth GK. FRY: a fast approximation to ROAST gene set test with mean aggregated set statistics. *F1000Research*. Published online 2016. doi:10.7490/f1000research.1113351.1

23. Lake BB, Chen S, Hoshi M, et al. A single-nucleus RNA-sequencing pipeline to decipher the molecular anatomy and pathophysiology of human kidneys. *Nat Commun*. 2019;10(1):2832. doi:10.1038/s41467-019-10861-2

24. Gu Z, Gu L, Eils R, Schlesner M, Brors B. circlize implements and enhances circular visualization in R. *Bioinformatics*. 2014;30(19):2811-2812. doi:10.1093/bioinformatics/btu393
